# Population geometry underlying context-dependent vocal flexibility in primate prefrontal cortex

**DOI:** 10.64898/2026.12.07.771847

**Authors:** Yukai Xu, Xinyi Gao, Ruichen Tao, Misako Komatsu, Joji Tsunada

**Affiliations:** State Key Laboratory of Cognitive Neuroscience and Learning, Faculty of Psychology, Beijing Normal University, 100875, China; Beijing Institute for Brain Research, Chinese Academy of Medical Sciences & Peking Union Medical College, Beijing, 102206, China; Chinese Institute for Brain Research, Beijing, 102206, China; Institute of Science Tokyo

## Abstract

A hallmark of human vocal communication is the ability to adjust speech according to communicative and environmental context, a form of context-dependent vocal flexibility. While recent neurophysiological studies in humans and non-human primates have identified cortical areas responsible for vocal perception and production, the specific neural computations that support flexible vocal control remain poorly understood, particularly at single neuron and population levels. To address this gap, we employed cortex-wide electrocorticography-based mapping and single-unit population activity analysis to investigate neural dynamics in freely vocalizing marmoset monkeys across systematically varied social-distance and ambient-noise contexts. Behavioral analyses demonstrated that monkeys, like humans, flexibly adjust their vocalizations, including call types and acoustic properties, in response to contextual changes. Neural recordings revealed that the dorsal prefrontal cortex, putative Brodmann areas 8 and 9, exhibited the earliest and greatest activity immediately before vocalization (pre-vocal activity), prospectively encoding call types with additional modulation by social and noise contexts. Population dynamics analyses, combined with decoding approaches, uncovered distinct neural trajectories during the pre-vocal period, with greater discriminability between social-distance contexts than between ambient-noise conditions. Social context was also associated with systematic shifts in the latent geometry of these trajectories, differentially displacing the centroids of call-type representations across contexts. These geometric relationships were consistent with decoding performances and with context-dependent behavioral biases in call selection. Together, these findings support dorsal prefrontal cortex as a candidate site in which communicative context and evolving vocal motor plans converge during flexible vocal preparation, and provide a comparative framework for studying population-level computations relevant to vocal and speech planning.

## Introduction

Vocal communication supports group cohesion and social bonds in both humans and non-human primates [1, 2]. A defining feature of human speech is flexible modulation of vocal output according to communicative context and environmental conditions, context-dependent vocal flexibility. Putative precursors of this ability are evident in non-human primates [3–7]. For example, both humans and other primates adjust vocal amplitude as a function of interlocutor distance [8–10] and increase vocal intensity in the presence of elevated background noise, an evolutionarily conserved phenomenon known as the Lombard effect [11–15]. Comparable flexibility extends to other acoustic dimensions: modulation of spectral features to avoid masking by ambient noise bands, and selection of particular call types or lexical/syllabic forms to enhance intelligibility in specific social or environmental situations (e.g., simplified lexical choices in humans; production of long-distance loud calls in monkeys) [16–20]. These parallels suggest that studying non-human primates can illuminate the neural mechanisms underlying flexible vocal and, ultimately, speech control.

Recent neuroimaging and physiological studies in humans have revealed the contributions of distinct frontal regions to speech production [21–31]. Pre-speech activity, an increase in neural activity beginning hundreds of milliseconds before vocal onset within dorsal frontal and ventrolateral (including Broca’s area) regions, has been linked to speech planning and timing control; whereas the precentral gyrus more directly contributes to articulatory execution [25–31]. Similar to humans, distributed frontal areas in marmoset monkeys, a powerful comparative model due to their rich, socially embedded vocal repertoire and their capacities for temporal and acoustic modulation of calls, encode sensory aspects of communication (including partner calls and ambient noise) as well as vocal motor production [32–39]. Furthermore, training paradigms in macaques have shown that volitional, cue-driven vocal initiation recruits ventrolateral prefrontal cortex and anterior cingulate cortex, revealing pre-vocal activity consistent with a role in higher-order control of vocal output [40–42]. Finally, prefrontal activity is modulated by whether the marmoset produces a vocal response to a partner’s call, indicating a form of context-dependent neural engagement [35, 39, 43, 44]. Together, these findings implicate frontal circuits in integrating perceptual, contextual, and motoric information for vocal behavior. Despite these advances, how frontal neural populations implement flexible adjustment of vocal output to changing social or environmental contexts is unknown. Here, we therefore asked whether prefrontal population activity represents emerging vocal motor plans and contextual variables within a low-dimensional geometry during the period preceding vocal onset, and how this pre-vocal activity relates to context-dependent vocal control [45].

To test this, we recorded prefrontal activity in freely vocalizing marmosets while systematically varying social distance and environmental noise conditions. Theta-band and high-gamma local field potential (LFP) power increased immediately before vocal production (pre-vocal activity), with these signals further encoding forthcoming call-type. Single-unit activity exhibited similar modulations, with subsets preferring a specific context. At the population level, we found structured pre-vocal trajectories integrating vocal production with contexts. Trajectories associated with different social-distance contexts were more separable than those associated with different noise conditions, and context-related shifts in geometric relationships among call-type trajectories appear to align with behavioral biases in call selection. These findings suggest that flexible vocal behavior is accompanied by systematic context-dependent changes in pre-vocal population structure in primate prefrontal cortex.

## Results

### Entire-cortical electrocorticography (ECoG) identified the dorsal prefrontal areas with the earliest and strongest pre-vocal activity

Pre-vocal activity, a change in neural activity beginning hundreds of milliseconds before vocal onset, has been described in the frontal cortex of humans and non-human primates and is hypothesized to encode motor commands to control specific aspects of vocal production [28, 37]. However, prior non-human primate studies sampled limited cortical extents, leaving the distribution and relative timing of pre-vocal signals across the cortex incompletely characterized [33, 34, 36, 37]. Human ECoG studies also often face limitations in cortical coverage. How is pre-vocal activity distributed across cortical areas, and where does it emerge earliest? Accordingly, our first goal was to obtain a cortex-wide map of time-locked vocal-production activity and to characterize the relative timing across areas. To this end, we conducted entire-cortical electrocorticography (ECoG) recording [46–48] while marmosets engaged in a relatively simple vocal interaction paradigm, antiphonal calling [49, 50]. In this paradigm, ECoG implanted subject monkeys vocally interacted with their partner under visually isolated condition. Under this condition, subjects mainly produced phee calls.

Time-frequency analysis aligned to subjects’ vocal onset showed prominent increases in high-gamma band power (50-100 Hz) beginning up to 0.5 second before call initiation across widespread frontal cortex, with comparatively weaker or later changes in other areas (Figure 1A). Cross-areal comparison of high-gamma peak times and amplitudes showed that prefrontal cortex (PFC) exhibited both the earliest onset and the largest pre-vocal elevations in all three monkeys (chi-square test on peak distributions across areas, p<0.05; Figure 1B,C). Within PFC, channels situated in the most dorsal/anterior sector, encompassing putative areas 8 and 9, consistently displayed the earliest and greatest high-gamma increases (chi-square test across PFC subregions, p<0.05; Figure 1D). These results suggest dorsal prefrontal cortex (dPFC) as a leading locus in the cortical sequence preceding vocal output.

**Figure 1.**
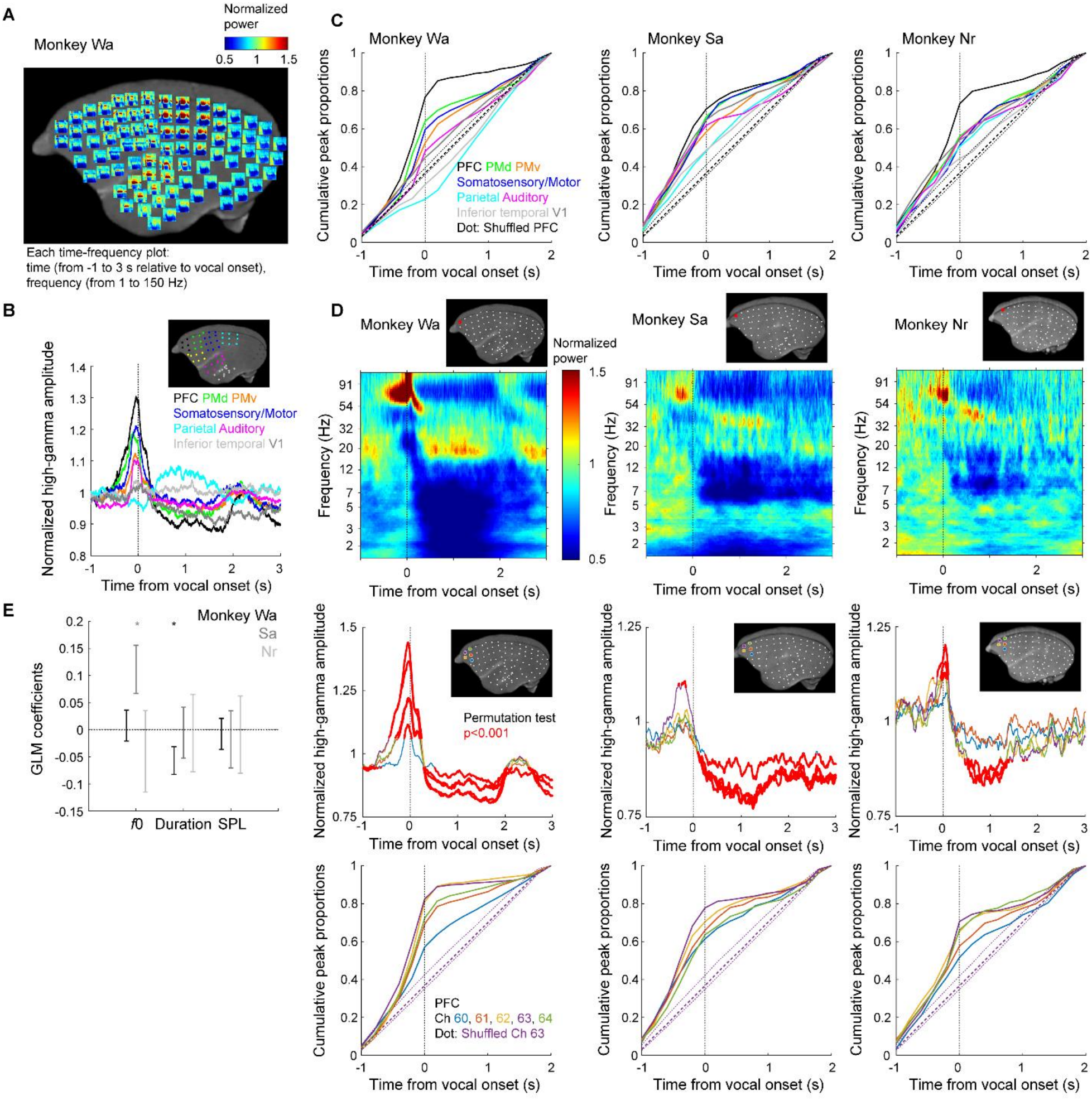
Macroscale electrocorticography (ECoG) mapping reveals early, strong pre-vocal high-gamma activity in dorsal prefrontal cortex (dPFC). (A) Time frequency plots of ECoG signal recorded from 96 channels over the entire cortical surface. Prominent pre-vocal activity in the high-gamma band (50-100 Hz) was observed in the dorsal part of the frontal cortex. (B, C) Prefrontal cortex (PFC) showed the earliest and greatest pre-vocal high gamma activity among recorded cortical areas, including dorsal premotor (PMd), ventral premotor (PMv), somatosensory and motor, parietal, auditory, inferior temporal, primary visual cortices. Median high-gamma amplitudes from 1s before to 3s after vocalization are shown in panel (B). Inset shows recording channels with color-coded cortical areas. Panel (C) shows the temporal distribution of peak activity across areas around vocal onset (from 1s before to 2s after vocal onset) for all three subject monkeys. Cumulative distributions were compared across cortical areas using Chi-square test. We also compared with shuffled data to test the peak distributions are different from chance (p<0.05), and only PFC shuffled result is shown. (D) Within PFC, the anterior and dorsal channel (dPFC) showed earliest and strongest pre-vocal activity. Time-frequency analysis of dPFC channel for three subjects (top). Insets indicate the location of dPFC channel (red dot). Comparisons within PFC channels showed that dPFC’s activity was statistically greater and earlier for all three monkeys (middle and bottom). Each recording channel’s location is color coded over the cortical surface in the inset. Cumulative distributions of high-gamma activity peak time were compared across PFC channels using Chi-square test and also compared with shuffled data, and only dPFC shuffled result is shown (bottom). (E) Generalized linear model (GLM) fitting showed that high-gamma band activity did not reflect vocal parameter variables. Coefficients of GLM fitting with their 95% confidence intervals are shown. Asterisks indicate p<0.05.

We further tested whether pre-vocal high-gamma activity encoded forthcoming vocal parameters (fundamental frequency *f*0, duration, call sound intensity [sound pressure level, SPL]) in pre-vocal activity using the generalized linear model (GLM) fitting (Figure 1E). We calculated the GLM coefficient as well as the partial *R*^2^ for each variable by comparing the full model with a model excluding that predictor. Across subjects, we did not observe a consistent pattern of significant pre-vocal encoding, and partial *R*^2^s were generally small (e.g., significant partial *R*^2^s were only observed for Sa’s *f*0 [partial *R*^2^= 0.05] and for Wa’s duration [0.02]). Thus, we found limited evidence for robust pre-vocal acoustic encoding in the ECoG signal. This apparent divergence from prior frontal acoustic-encoding reports [37] may reflect methodological differences between our coarse, epidural ECoG signals and previous intracortical or local-field recordings, which can afford higher spatial resolution and potentially greater sensitivity to fine-grained motor-acoustic features.

In contrast to the pre-vocal increase, activity during the vocalization itself was largely suppressive in both theta and high-gamma bands over prefrontal regions (Figure 1A,B), and GLM fitting did not show a clear vocal-parameter-dependency across animals (significant GLM coefficients: Sa’s duration [partial *R*^2^= 0.084], SPL [0.041]; Wa’s *f*0 [0.016], SPL [0.027]). Other cortical areas also showed net suppression, with the exception of a slower, modest high-gamma elevation emerging in parietal cortex (Figure 1B).

Having identified dPFC as a candidate area from cortex-wide recordings during antiphonal calling, we next examined how marmosets adjusted their vocal behavior under the contextual manipulations used to investigate context-dependent vocal control.

### Marmosets adjust call-type usage and vocal acoustics in response to contextual manipulations

Given previous findings reporting context-dependent vocal behavior in primates[9–15], we tested whether marmosets systematically alter their vocal behavior in response to experimentally manipulated social distance and ambient noise (Figure 2A-C). Both subjects modulated call-type selection and acoustics as a function of partner distance, consistent with context-dependent vocal strategies [9, 10]. Monkey H predominantly produced trillphee calls in the close condition (44%), whereas phee calls became dominant when the partner was far (49%, pairwise chi-square test, p<0.001). Monkey J favored trill calls in both contexts, yet the proportion differed significantly (90% close vs. 67% far; p<0.001). Thus, both animals showed distance-dependent shifts in call-type usage, albeit with individual-specific repertoires.

**Figure 2.**
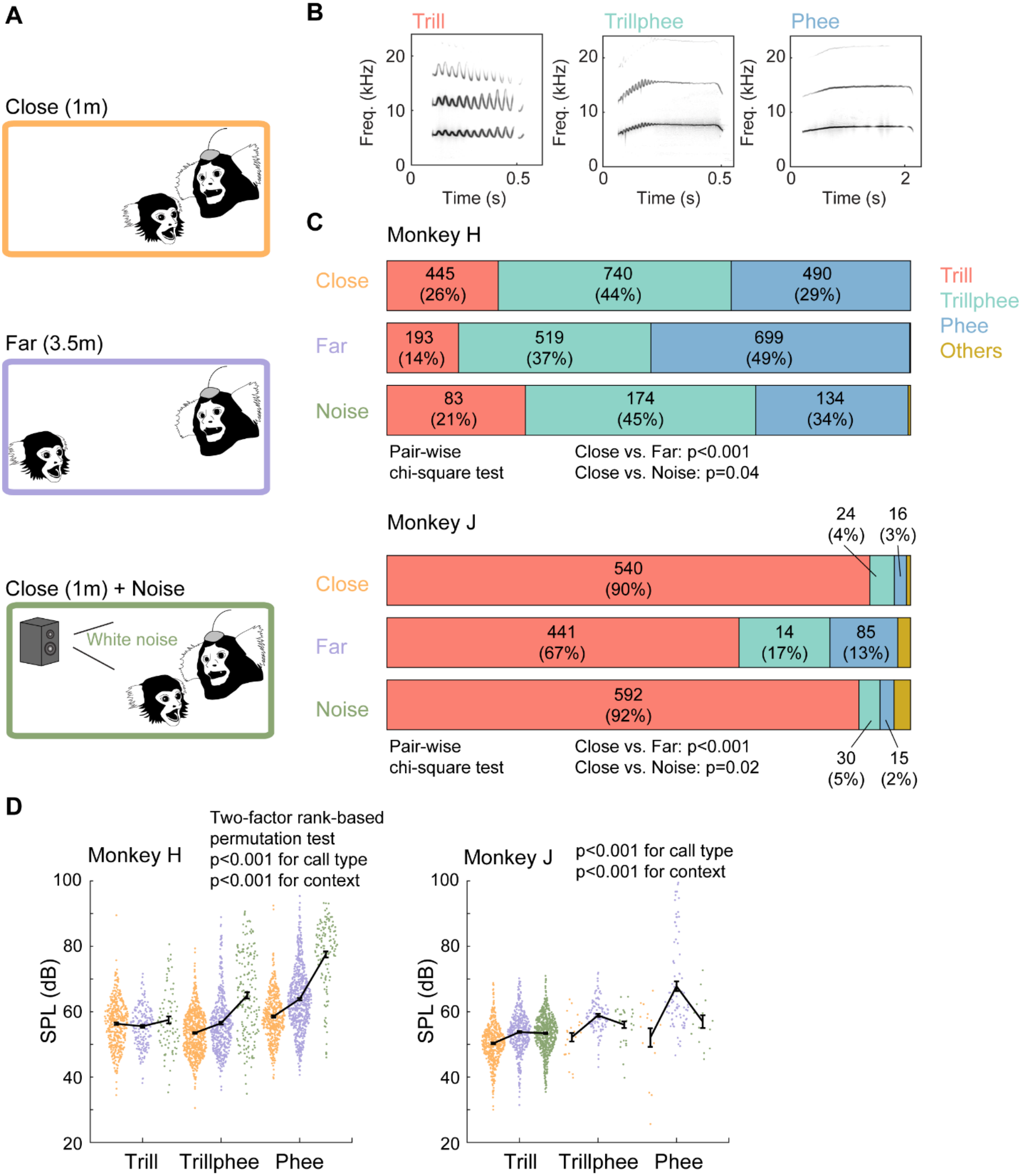
Marmosets change call-type usage and vocal acoustics across social-distance and ambient noise contexts. **(A)** Behavioral paradigm. We manipulated (1) social distance (Close: 1 m vs. Far: 3.5 m separation between subject and partner) and (2) acoustic environment (no noise vs. Noise: continuous 70 dB SPL white noise delivered at the subject’s position). **(B)** Sound spectrograms of typically observed three call types: trill (left), trillphee (middle), and phee (right). **(C)** Call-type distribution. The relative proportions of trill, trillphee, and phee calls differed across contexts (data pooled over all recording sessions). Pairwise context contrasts (Close vs Far; Close vs Noise) were evaluated with Chi-square tests on call-type proportions. **(D)** Sound pressure level (SPL; RMS amplitude after uniform offline noise reduction) modulations across contexts for each call-type. Top: monkey H. Bottom: monkey J. SPLs were statistically tested by two-factor rank-based permutation test (call type and context as factors, 500 times permutation).

Social distance also influenced vocal parameters. Both monkeys increased call intensity (SPL) in the Far context, with a larger gain for phee calls (Figure 2D; two-factor rank-based permutation test with pairwise comparisons, context as factor: p < 0.001 for both monkeys). In contrast, call duration and *f*0 showed context-related changes only in some call types, with variable direction of modulations across call types and animals (Figure S1). We therefore modeled context, SPL, duration, and *f*0 effects as covariates in subsequent neural analyses. Together, these behavioral results indicate that changes in call-type usage and vocal intensity were the most consistent responses to increased distance.

We next examined whether elevated ambient noise (from 30 dB standard condition to 70 dB) induced analogous adjustments. Call-type distributions changed modestly yet significantly relative to the quiet close condition (Figure 2C; Monkey H: p = 0.04; Monkey J: p = 0.02). As expected for a Lombard-like response, call intensity increased across all call types in both animals (Figure 2D; two-factor rank-based permutation test with pairwise comparisons, context as a factor: p < 0.001). In contrast, no consistent noise-related shifts emerged for other acoustic parameters (e.g., *f*0, duration), mirroring the selective modulation pattern seen in the distance manipulation (Figure S1). Thus, call-type selection and intensity were the most robust behavioral correlates of the contextual manipulations.

### Local field potentials (LFPs) in the dorsal prefrontal cortex represent call-type information, with modest contextual modulation

The above ECoG mapping and behavioral results motivated single-unit recordings in dPFC to ask whether dPFC pre-vocal activity is related to context-dependent vocal behavior. We recorded local field potentials (LFPs) and single-unit activity from the dPFC, including Brodmann area (BA) 8 and 9, while marmosets voluntarily produced vocalizations under manipulated social distance and environmental noise contexts. As an initial validation of the recording sites, we examined pre-vocal LFP dynamics. Extracellular LFPs showed a pre-vocal activity pattern distinct from the epidural ECoG signal: a pronounced increase in theta-band power (Figure 3A,B), consistent with our prior extracellular findings [37], accompanied by only modest high-gamma (50-100 Hz) increases (Figure 3A and S2) , in contrast to the stronger high-gamma seen in ECoG. Nevertheless, these pre-vocal increases in both theta and high-gamma activity encoded call type information. The greatest pre-vocal increases preceded trill calls for monkey H and trillphee calls for monkey J; in both monkeys, phee calls evoked the weakest pre-vocal activity (Figure 3B and S2; Kruskal-Wallis test, p<0.001 for monkey H left hemisphere, p<0.001 for monkey J right and left hemispheres). Thus, dPFC LFPs distinguished forthcoming call types prior to onset.

**Figure 3.**
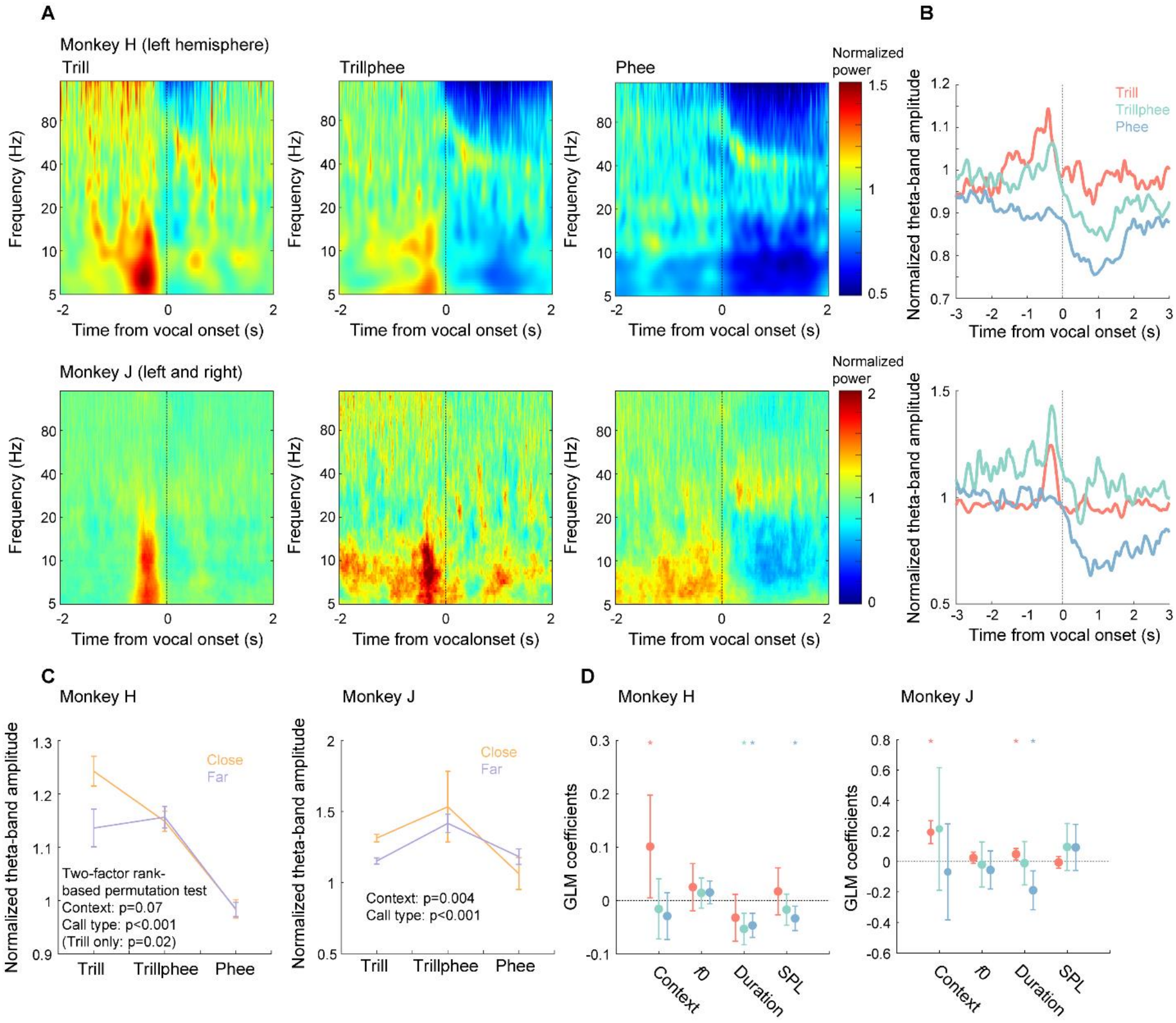
Local field potentials (LFPs) in dPFC represent call type information, with further encoding of behavioral contexts. **(A)** Time frequency analysis of LFPs recorded from dorsal frontal cortex of two monkeys (top: monkey H left dPFC, bottom: monkey J bilateral) showed a pre-vocal increase in theta band activity accompanied by modulation across call types. The color indicates LFP time-frequency power normalized by the median baseline power. **(B)** Time courses of theta-band activity around vocal onset are shown. (**C**) Pre-vocal activity changed by contextual manipulations. Line plots show mean and standard error of theta-band pre-vocal activity for each call type and for each context (pre-vocal period: from 0.5s before to vocal onset). We tested the effect of contextual manipulations on pre-vocal activity using two-factor rank-based permutation test (contexts and call types as factors). (**D**) GLM fits for pre-vocal theta-band activity for each call type with vocal parameter variables. Coefficients of GLM fitting with their 95% confidence intervals are shown. Asterisks indicate p<0.05.

**Figure 4.**
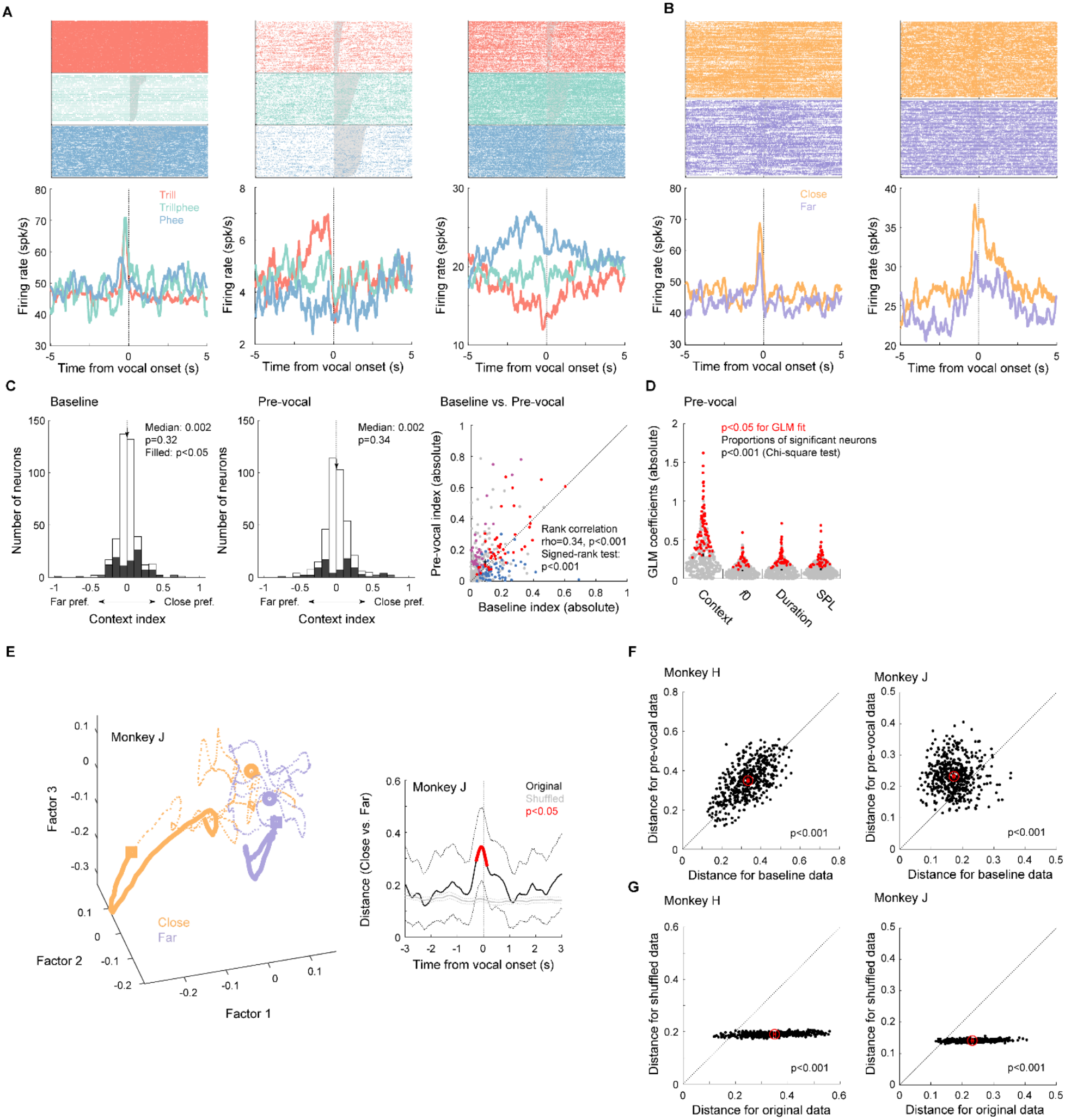
Call-type selective single-unit activity and distinct neural population dynamics across social-distance contexts. **(A)** Example single units exhibiting pre-vocal and vocal firing modulations with preferences to trill and trillphees (left), trill (middle), and phee (right). These neurons further exhibited heterogeneous temporal dynamics: faster (left) and slower dynamics (middle and right panels). **(B)** Two example neurons showing firing-rate modulation by social-distance context (Close vs. Far). Because of limited calls per context, the following single-unit analyses focused on one call type per monkey (Monkey H: trillphee; Monkey J: trill). The neuron in the left panel showed stronger modulations in pre-vocal period whereas the neuron in the right showed modulation spanning baseline, pre-vocal, and vocal periods. **(C)** Context index distributions for baseline (left) and pre-vocal (middle) periods: positive values indicate Close preference, negative Far. Statistical significance of each index value was tested by Wilcoxon rank sum test (p<0.05; filled bars). Arrows indicate median values. Population bias was tested with Wilcoxon signed-rank test (index vs. 0). Furthermore, absolute index values during the pre-vocal period exceeded baseline values (right; Wilcoxon signed rank test, p<0.001). In the right plot, red dots showed significant index values for both baseline and pre-vocal while purple (pale blue) dots showed significant indices for the pre-vocal (baseline) period. Mean and standard error of all data points are shown as a black symbol with error bars. **(D)** GLM fitting for each neuron’s pre-vocal firing rate to vocal parameters is shown for both monkeys (red coefficients: p<0.05). Mean and standard error of each variable is shown. Proportions of significantly modulated neurons per variable are tested with Chi-square tests. **(E)** Gaussian process factor analysis (GPFA) projecting population activity into 3D latent space. For each iteration of random sampling of pseudo population data, we got two trajectories for social-distance contexts (Close: orange, Far: purple). For each trajectory, a circle indicates 4s before vocalization, a diamond indicates 1s before vocalization, thick segment is for the pre-vocal period (-1s to vocal onset), thin dot line is for other time periods. The trajectories between contexts are quantified by calculating Euclidean distance during the pre-vocal period. Time course of the trajectory distance is shown in the right panel. Original data was compared with results obtained from the shuffled data where the context labels are randomized (500 times randomization). Shuffled data’s 95% confidence intervals were used to determine original data’s statistical significance (red line: p<0.05), demonstrating distinct trajectories during pre-vocal period. **(F)** Mean trajectory distance during pre-vocal period for original pseudo population vs. corresponding baseline data, showing greater separation in original data (Wilcoxon signed-rank test). Mean and standard error values are shown in red. **(G)** Mean trajectory distance during pre-vocal period for original pseudo population vs. corresponding shuffled data (average of 500 times randomization), showing greater separation in original data (Wilcoxon signed-rank test).

We next asked whether these pre-vocal signals are further modulated by contextual manipulations. We first discuss the effect of social-distance manipulations (Figure. 3-5) and then ambient noise manipulations later (Figure 6). Across sites, we found modest, but significant modulations in pre-vocal LFPs by social-distance contextual manipulations (Figure 3C; two-factor rank-based permutation test with call type and context as factors, p=0.07 [context] for monkey H, p=0.02 [context effect for trill calls], p=0.004 [context] for monkey J right and left hemispheres). These results suggest that contextual modulation was weaker than call-type-related modulation at the LFP level.

**Figure 5.**
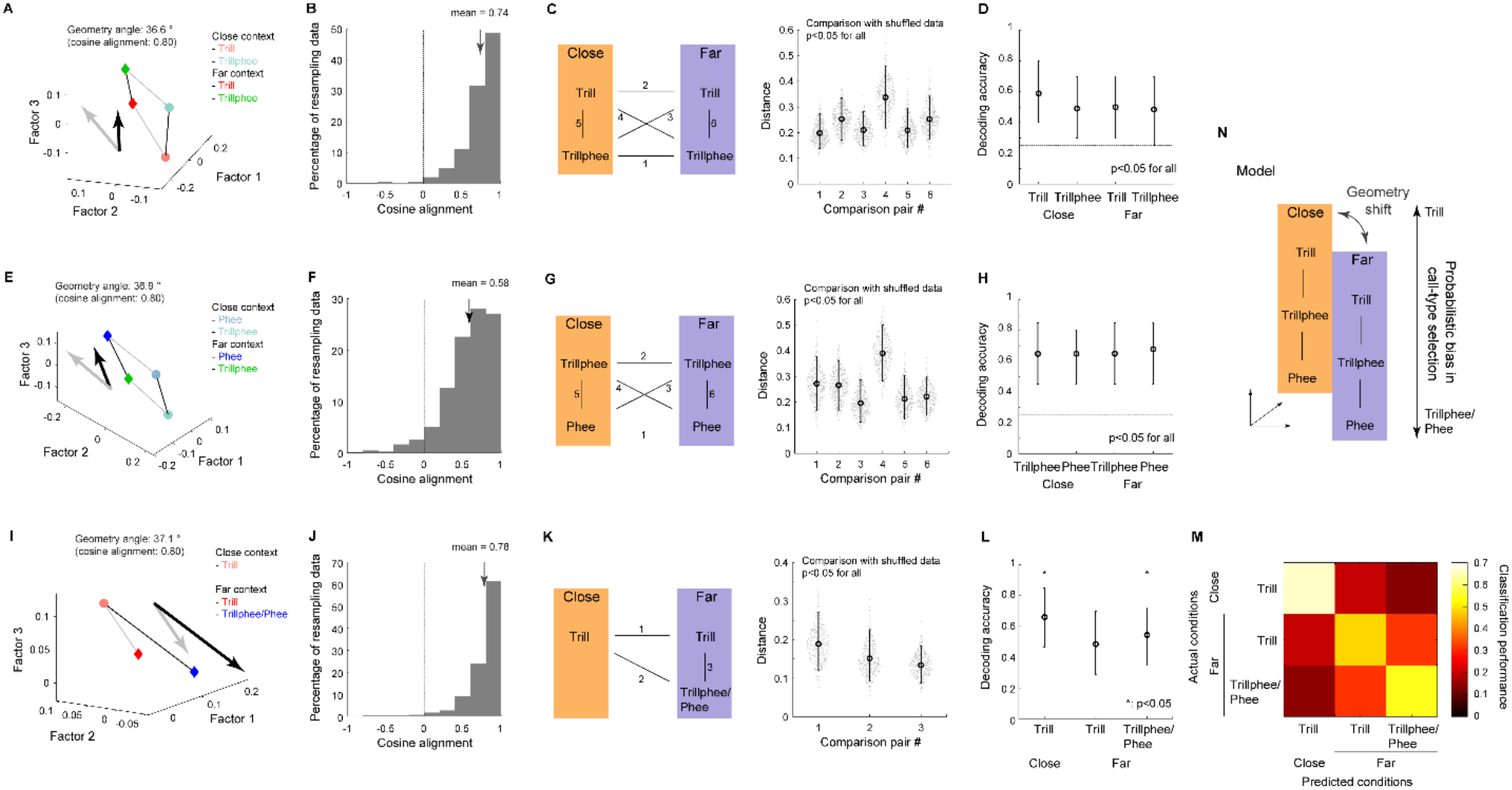
Joint encoding of call type and social-distance context in dPFC population activity. **(A)** Monkey H’s centroids of GPFA latent trajectories (top 3 dimensions) for an example pseudo-population of 82 neurons constructed from pooled sessions (20 trill and 20 trillphee calls per context; 80 calls total). Black (Gray) arrow indicates context-shift (call-type) vector. The shift from trill(Close) to trill(Far) is directed toward the trillphee region, such that trill(Far) and trillphee(Close) occupy relatively compressed positions, whereas trill(Close) and trillphee(Far) are strongly separated. **(B)** Quantification of geometric alignment in the same dataset. Cosine alignment was computed between the context-shift vector and the call-type axis across bootstrap replicates. Positive values indicate that context-related displacement occurs in a direction similar to the neural dimension separating call types; values near zero indicate orthogonality. **(C)** Pairwise comparison using Euclidean distances, illustrating the same asymmetry in cross-context, cross-call-type separations: trill(Close)-trillphee(Far) is maximal; trill(Far)-trillphee(Close) is comparatively compressed. **(D)** Multiclass LSTM decoding of the four conditions (trill/trillphee × Close/Far) using pre-vocal firing rates (1 s window before vocal onset) from the pseudo-population. Neural network performance (mean ± 95% confidence intervals [CIs]) exceeded chance (25%) for all conditions. **(E)** Monkey H’s centroids of GPFA latent trajectories for an example pseudo-population of 145 neurons constructed from pooled sessions (20 phee and 20 trillphee calls per context; 80 calls total). Black (Gray) arrow indicates context-shift (call-type) vector. The shift from trillphee(Close) to trillphee(Far) is directed toward the phee region, such that phee(Close) and trillphee(Far) are relatively compressed, whereas phee(Far) and trillphee(Close) are strongly separated. **(F)** Cosine alignment between the context-shift vector and the call-type axis for the dataset in **(E)**, computed across bootstrap replicates. Positive values indicate that context-related displacement is aligned with the neural dimension separating phee and trillphee. **(G)** Pairwise Euclidean distances mirror the asymmetry: phee(Far)-trillphee(Close) is maximal; phee(Close)-trillphee(Far) is comparatively compressed. **(H)** Multiclass LSTM decoding of the four conditions (pheel/trillphee × Close/Far) from pre-vocal firing rates. Mean accuracy ± 95% CIs exceeded chance (25%) for all conditions. **(I)** Monkey J’s centroids of GPFA latent trajectories for an example pseudo-population of 39 neurons constructed from pooled sessions (23 trills in Close and Far contexts and 23 trillphee/phee calls in Far context; 69 calls total). The context shift from trill(Close) to trill(Far) was directed toward trillphee/phee(Far) representation. Black (Gray) arrow indicates context-shift (cross-condition, but not call-type axis) vector. **(J)** Cosine alignment for monkey J was computed between the context-shift vector (i.e., trill(Close) vs. trill(Far)) and the cross-condition direction (i.e., trill(Close) vs. trillphee/phee(Far)) across bootstrap replicates. Positive values indicate that the context shift from trill(Close) to trill(Far) was directed toward the trillphee/phee representation. **(K)** Pairwise Euclidean distances corroborate the same geometric relationships. **(L)** Multiclass LSTM decoding of the three conditions (trill in Close, trill in Far, trillphee/phee in Far) using pre-vocal firing rates. Neural network performance (mean ± 95% CIs) exceeded chance (33%) except for trill calls in Far context. (**M**) Confusion matrix highlighting misclassification of trill(Far) as trillphee/phee(Far), consistent with overlap in latent geometry. (**N**) Proposed working model. Across datasets, social-distance context systematically shifted latent population geometry, along a neural dimension related to call type, and these shifts appear to be consistent context-dependent biases in call selection.

**Figure 6.**
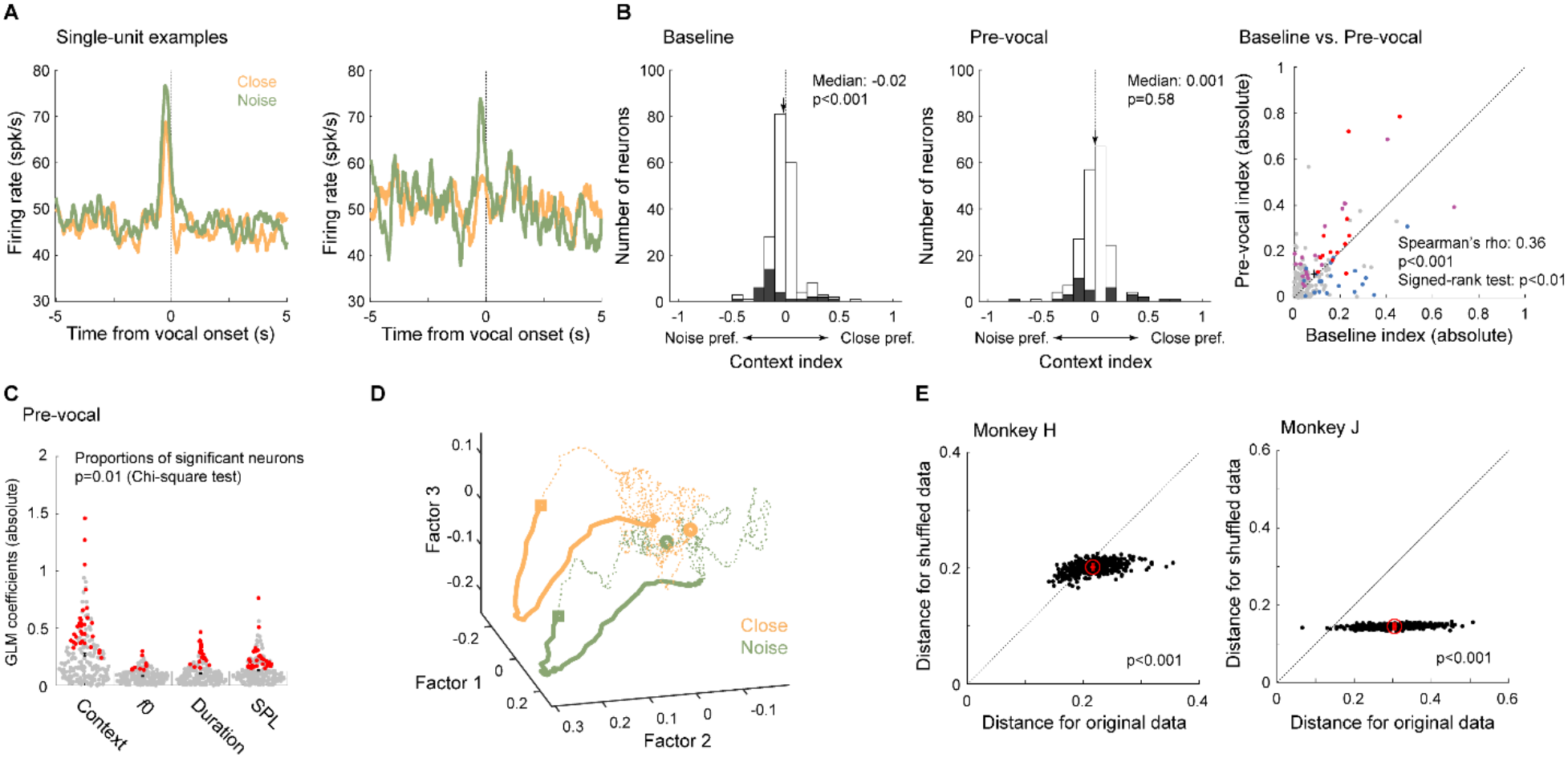
Context dependence of dPFC single-unit spiking under Noise vs. no-noise (Close) context. **(A)** Two example single units exhibiting pre-vocal firing modulation by noise context are shown. **(B)** Context index distributions for baseline (left) and pre-vocal (middle) periods: positive values = Close preference; negative = Noise preference. Arrows indicate median values. Statistical significance of each index value was tested by Wilcoxon rank sum test (p<0.05; filled bars). Population bias of context indices was tested with Wilcoxon signed-rank test. Furthermore, absolute index values during the pre-vocal period were significantly greater than baseline value (right; Wilcoxon signed rank test, p<0.001). In the right plot, red dots showed significant index values for both baseline and pre-vocal while purple (pale blue) dots showed significant indices for the pre-vocal (baseline) period. Mean and standard error of all data points are shown as a black symbol with error bars. **(C)** GLM coefficients of each neuron’s pre-vocal firing rates with vocal parameter variables are shown for both monkeys (red: p<0.05). Proportion of the significantly modulated neurons across variables are tested with Chi-square test. **(D)** Example GPFA latent 3D trajectories for Close (orange) and Noise (green) contexts. For each trajectory, a circle indicates 4s before vocalization, a diamond indicates 1s before vocalization, thick line is for the pre-vocal period, thin dot line is for other time period. **(E)** Mean pre-vocal trajectory distance for each original pseudo population and corresponding shuffled data (average of 500 times label randomization) shows greater separation for original data (Wilcoxon signed rank test). Mean and standard error values are shown in red.

To quantify information content more systematically, we fit GLMs relating pre-vocal LFP activity to social-distance context and vocal parameters (duration, *f*0, SPL). Context showed a significant relationship with pre-vocal activity in trill calls (p<0.05; partial *R*^2^ for context: 0.007 for monkey H and 0.03 for monkey J), whereas vocal parameters did not yield consistent predictive contributions across monkeys (Figure 3D). Thus, at the LFP level, dPFC activity was more strongly related to upcoming call type than to the tested contextual or acoustic variables, although social-distance effects were detectable in a subset of conditions.

### dPFC single-neuron encoding of call type and social-distance context in the pre-vocal period

How do individual dPFC neurons represent call type and social-distance context during the pre-vocal period? One hypothesis is that individual neurons are tuned to particular contexts, but heterogeneous preferences across neurons cancel out at the population level, yielding weaker contextual signals in aggregate measures such as LFPs. To test this, we examined single-unit modulation by call type and social-distance context.

As shown in Figure 4A, we found neurons with call-type selective activity in dPFC. A substantial fraction of neurons showed call-type-dependent firing in the pre-vocal period or during vocal production (pre-vocal: 38% [151 of 399 recorded neurons]; during vocalization: 51% [203 of 399]). Temporal profiles were heterogeneous: some neurons exhibited tightly time-locked pre-vocal increases (Figure 4A, left), whereas others displayed more loosely aligned modulations extending over broader pre-onset windows (Figure 4A, middle/right), indicating diversity in the temporal profiles of pre-vocal activity across the population.

Furthermore, a subset of neurons exhibited social-distance context effects in pre-vocal activity. For example, the neurons in Figure 4B fired more strongly in the Close context than the Far context. To quantify this, we assessed both a pre-vocal window and an earlier “baseline” window (-3.0 to -2.5 s relative to vocal onset) to determine whether contextual information reflects a slowly varying state or a preparatory modulation emerging immediately before vocal initiation. It should be noted that, because of call-type availability biases (see Figure 2), the following single-unit context analyses were mainly restricted to specific call types: trillphee for Monkey H and trilll for Monkey J. Across neurons, 21% (80/387) displayed contextual modulation in pre-vocal activity (Figure 4C). There was no significant population bias toward either Close or Far preference (median context index 0.002; Wilcoxon rank-sum test, p=0.34). Baseline activity also showed contextual modulation in a similar fraction (26% [104/398]; chi-square comparison of proportions baseline vs pre-vocal, p=0.07). Although pre-vocal and baseline context modulation strengths were correlated (Spearman’s rho=0.34, p<0.001), pre-vocal effects were significantly larger (Wilcoxon signed-rank test, p<0.001). These results suggest that while part of the contextual signal represented as a slower state change in baseline firing, while an additional component appears in the pre-vocal period.

To assess whether recent partner vocalizations influenced pre-vocal modulation, we compared changes in firing rate during the pre-vocal window between subject vocalizations with and without a preceding partner call. Overall, a subset of neurons showed significant differences between these conditions: 7% (20 of 271 tested) for monkey H’s trillphee and 10% (7 of 72 tested) for monkey J’s trill (Wilcoxon rank-sum test, p<0.05). And only a small proportion of neurons showed modulation associated with both the presence of a preceding partner call and context: 3% (7 of 271) for monkey H’s trillphee and 4% (3 of 72) for monkey J’s trill. This finding suggests that the presence of a recent partner call alone does not account for the pre-vocal modulations.

Furthermore, to test whether pre-vocal spiking modulation attributed to context could instead be explained by forthcoming vocal features, we fit GLMs to each neuron’s pre-vocal firing, including predictors for social-distance context, call duration, *f*0, and SPL. A larger fraction of neurons showed a significant main effect of context (19% [74/395]) than of any acoustic parameters (Figure 4D; overall chi-square test, p<0.001; pairwise chi-square tests comparing context with each other predictor, p < 0.05 for all). Interestingly, the partial *R*^2^ was significantly greater for SPL (mean ± SE: 0.056 ± 0.003) than others (context: 0.018 ± 0.002; f0 0.021 ± 0.002; duration: 0.020 ± 0.002; Kruskal-Wallis test, p<0.001). These suggest that the behaviorally relevant variables, context and call amplitude, are represented by dPFC neurons. Thus, pre-vocal modulation predominantly reflects social-distance context as well as accompanying variations in vocal parameters. Together, these findings indicate that dPFC neurons are modulated by both upcoming call type and social context before vocal onset.

### Distinct neural population dynamics encode social-distance contexts

To assess whether the subset of single neurons carrying contextual (social-distance) information yields a separable representation at the population level, we analyzed call-onset-aligned ensemble activity using Gaussian Process Factor Analysis (GPFA). GPFA combines a latent Gaussian process prior with factor analysis to extract low-dimensional, smoothly varying neural trajectories [41, 51]. We embedded binned spiking from pseudo-populations into a high-dimensional space and projected onto three latent factors.

Because simultaneously recorded neuron counts were limited, we constructed pseudo-populations by pooling units that met call-count criteria: neurons with at least 20 trillphee calls per context (Close, Far) for monkey H or 30 trill calls per context for monkey J. This yielded 221 neurons (monkey H) and 86 neurons (monkey J). For each GPFA iteration, we randomly subsampled an equal number of calls (20 trillphees for monkey H; 30 trills for monkey J) per context and used the associated spike trains to fit the model. We repeated this resampling and GPFA embedding 500 times.

Resulting latent neural trajectories diverged between Close and Far contexts (Figure 4E), revealing distinct population dynamics. For each iteration, we computed the Euclidean distance between the two context trajectories across time. The distance time course showed a significant increase around vocal onset, coinciding with the pre-vocal window characterized above at the LFP and single-neuron analyses. In contrast, distances remained comparatively low during the baseline period, indicating minimal contextual separation prior to preparatory modulation. Statistical comparison of trajectory distances between baseline and pre-vocal epochs confirmed significantly greater separation in the pre-vocal period for both monkeys (Figure 4F; Wilcoxon signed-rank test: monkey J, p<0.001; monkey H, p<0.001). To test whether these separations exceeded sampling variability, we compared distances from the original labeling to a shuffle control in which context labels were randomized (Figure 4G). Pre-vocal distances for the original data exceeded those from shuffled datasets, demonstrating statistically distinct population trajectories for Close versus Far contexts (Wilcoxon signed-rank test, p<0.001 for both monkeys). Finally, to confirm whether this result did not simply depend on differences in baseline activity, we conducted a similar analysis after subtracting the context-specific baseline activity. Pre-vocal separation remained significant after baseline subtraction (Figure S3A). These results demonstrate that dPFC population activity differed between Close and Far contexts during the period preceding vocal onset.

Because this analysis was restricted to one call type per animal, it addresses contextual modulation within call class rather than the joint population structure of call type and context. We therefore next analyzed a subset of recordings in which both factors were sufficiently sampled.

### Joint population structure of call type and social-distance context

Whereas the above GPFA analysis focused on a single call-type and found shifts of the trajectories by social-distance contexts, we next asked what these shifts mean geometrically when call type and social-distance context were considered jointly (Figure 5). One possible approach for separating these factors would be demixed principal component analysis. However, because our main aim was to quantify the relative arrangement of condition-specific pseudo-population trajectories in state space rather than to decompose variance into marginal components, we instead opted for direct geometric analyses of trajectory displacements.

For monkey H, we used 82 neurons recorded for 20 calls of both trill and trillphee in each context (Figure 5A-D), and found that centroids of pre-vocal trajectories were separated not only by context but also by call type. Notably, the shift from trill(Close) to trill(Far) trajectories pointed toward the trillphee(Close/Far) regions (a bootstrap example in Figure 5A), suggesting that social-distance context displaced activity along the neural dimension that separated the two call types. We quantified this directly by comparing the context-shift vector with the call-type vector (Figure 5B). These two vectors were reliably aligned (mean cosine alignment = 0.74; bootstrap test [*H*_0_: cosine alignment = 0], p<0.01), indicating that most of the context-related displacement lay along the call-type axis. Consistent with this geometry, we found an asymmetry in cross-call-type, cross-context distances: the separation between trill(Close) and trillphee(Far) was maximal, whereas trill(Far) and trillphee(Close) were comparatively compressed (Figure 5C). Despite variability in pairwise distances, decoding with a long short-term memory (LSTM) classifier reliably distinguished all four experimental conditions (2 call types × 2 contexts) using pre-vocal activity (Figure 5D), consistent with joint population structure related to both call type and context.

A second monkey H dataset (145 cells) with 20 calls of both phee and trillphee per context produced analogous structure (Figure 5E-H): the shift of trillphee(Close) to trillphee(Far) centroids was directed toward the phee region (an example shown in Figure 5E). Quantitatively, context shifts again tended to align with the call axis (Figure 5F), although less consistently than in the first joint test group (mean cosine alignment = 0.59; bootstrap test, p<0.01). Correspondingly, pairwise distances were asymmetric: phee(Far) and trillphee(Close) were more separated, whereas phee(Close) and trillphee(Far) were relatively closer (Figure 5G), and all four conditions were reliably decoded (Figure 5H).

Monkey J offered a more limited test (39 neurons; 23 trills in Close and Far, plus 23 trillphee/phee calls in Far) because one of the four call-by-context combinations was unavailable. Even so, centroid structure again separated by both context and call type (Figure 5 I-M). Importantly, the geometry shift of trills from Close to Far pointed toward the trillphee/phee region (an example in Figure 5I). Consistently, despite missing combination for the analysis, the observed context shift for trill calls was again aligned with the direction toward trillphee/phee region (Figure 5J; mean cosine alignment = 0.78; bootstrap test, p<0.01). Pairwise distances were again consistent with this geometry: trills(Far) were closer to trillphee/phee(Far) than to trills(Close), pairwise distances differed significantly across comparisons (Figure 5K), and decoding failed specifically for trills(Far) due to misclassification as trillphee/phee(Far). This failure mode is consistent with overlapping latent geometry among these conditions (Figure 5L,M).

Together, these analyses suggest that social-distance context systematically shifted pre-vocal population structure in a direction that often overlapped with the neural dimension separating call types. Such context-driven shifting appears to parallel behavioral biases in call selection (Figure 5N).

### Context-dependent dPFC population dynamics under ambient noise manipulation

We next asked whether acoustic context (ambient noise) modulates pre-vocal dPFC activity, similar to social-distance effects. Within the Noise context, pre-vocal LFPs showed no clear call-type dependence (Kruskal-Wallis test, p=0.79 for monkey H, p=0.05 for monkey J). Moreover, comparing Close vs Noise contexts, LFPs showed inconsistent main effects across monkeys (two-factor rank-based permutation test with context as a factor, p=0.003 for monkey H, p=0.48 for monkey J); GLM analyses also stratified by call type revealed context-related modulation for monkey H’s phee calls and monkey J’s trill calls (Figure S4; p<0.05 for context; partial *R*^2^: 0.03 for monkey H and 0.005 for monkey J).

In contrast to these limited LFP effects, a subset of single units exhibited significant context-dependent firing, with greater modulation in pre-vocal period compared to baseline period (Figure 6A,B; Wilcoxon signed-rank test, pre-vocal vs baseline, p<0.001). Further, neuron-wise GLM analyses indicated that pre-vocal modulation was driven predominantly by the context predictor: 16% (32/202) of tested neurons showed significant contextual effects, whereas other vocal parameters contributed weakly (Figure 6C; overall chi-square test comparing proportions of significantly modulated neurons across predictors, p=0.01). Consistent with social-distance manipulations, the partial *R*^2^ was significantly greater for SPL (mean ± SE: 0.056 ± 0.002) than others (context: 0.011 ± 0.001; *f*0 0.021 ± 0.001; duration: 0.020 ± 0.002; Kruskal-Wallis test, p<0.001), further supporting dPFC’s encoding of the behaviorally relevant variables.

To test whether this single-unit contextual effect was reflected at the population level, we performed GPFA on pseudo-populations (95 neurons, monkey H; 79 neurons, monkey J). Latent trajectories for Close vs. Noise contexts diverged in the pre-vocal window (Figure 6D,E). Euclidean trajectory distances during the pre-vocal period were significantly greater than during baseline (baseline vs pre-vocal: Wilcoxon signed-rank test, p<0.001 for monkey H; p<0.001 for monkey J), exceeded those from shuffled-label datasets (Wilcoxon signed-rank test, p<0.001 for monkey H; p<0.001 for monkey J), and remained significant after baseline subtraction (Figure S3B). These findings indicate that ambient-noise context was also associated with shifts in pre-vocal dPFC population activity, although the effects were generally weaker than those observed for social distance.

### dPFC population activity differentiates social-distance and ambient-noise contexts

Having characterized social-distance (Close vs Far) and ambient-noise (Close vs Noise) effects separately, we next compared how all three contexts occupy dPFC population state space. We projected activity from all conditions into a common GPFA latent space (Figure 7A; 95 neurons, monkey H; 79 neurons, monkey J). Pre-vocal trajectories for Close and Noise appeared more similar to each other than either was to Far, consistent with earlier pairwise projections (Figures 4E and 6D). Quantitative pairwise trajectory distance analyses revealed significant separations, but the relative magnitudes of Close–Far vs. Close–Noise distances differed across monkeys (Close–Far > Close–Noise in monkey H; Close–Noise > Close–Far in monkey J; Wilcoxon signed-rank test, p<0.001 for both comparisons), motivating a decoding analysis to assess whether context information is present in the population activity beyond what is captured by pairwise trajectory distances.

**Figure 7.**
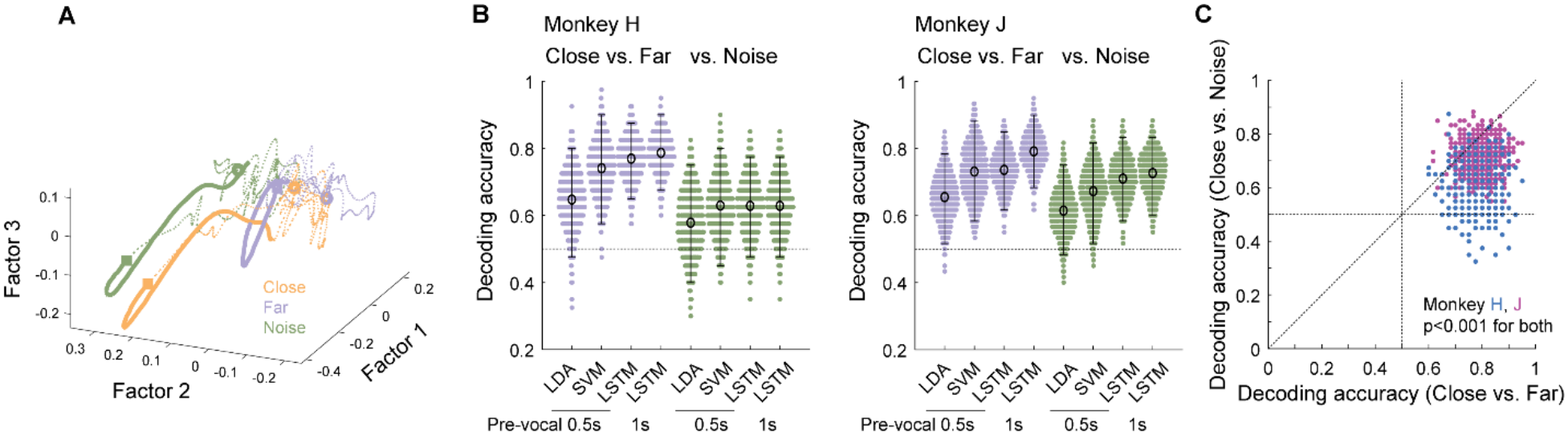
dPFC population activity discriminates social-distance (Close vs. Far) context more strongly than ambient noise (Close vs. Noise). (A) GPFA projection of dPFC population activity across three contexts (Close: orange, Far: purple, Noise: green). For each trajectory, a circle indicates 4s before vocalization, a diamond indicates 1s before vocalization, thick segment is for the pre-vocal period, thin dot line is for other time period. (B) Context decoding accuracies (LDA, SVM, LSTM) using pre-vocal activity (0.5 s or 1.0 s windows). Each iteration yields a purple dot (Close vs Far) and green dot (Close vs Noise). Median and 95% confidence intervals are shown as black mark with error bar. Chance levels are shown as dot lines. Left panel is for monkey H and Right for monkey J. (C) Direct comparison of decoding performance: social-distance vs ambient noise (Monkey H: blue; Monkey J: pink). Better performance for social-distance decoding (Wilcoxon signed rank test, p<0.001 for both monkeys).

We therefore assessed context discriminability using multiple classifiers spanning linear to recurrent architectures: linear discriminant analysis (LDA), support vector machine (SVM), and a long short-term memory (LSTM) neural network. Decoders operated directly on binned pre-vocal firing rates (0.5 or 1 s window before vocal onset) from the pseudo-population rather than on GPFA projections, to avoid constraining information to the leading latent dimensions (Figure 7B). The LSTM achieved the highest cross-validated accuracy for both monkeys. Accuracy for distinguishing Close vs Far exceeded that for Close vs Noise (Figure 7C; Wilcoxon signed-rank test, p<0.001). This finding was confirmed with data subtracted the context-specific baseline activity (Figure S3C). These suggest that social-distance context was more readily decodable than ambient-noise context from dPFC pre-vocal activity.

Several secondary analyses, including comparisons between decoder performance and GPFA trajectory distance, leave-one-neuron-out ablations to test each neuron’s contribution to decoding accuracy, and correlations with neuron-wise GLM coefficients, yielded patterns generally consistent with stronger social-distance than ambient-noise effects in dPFC pre-vocal activity (Figure S5).

### Validation of social-distance encoding under repetition and interleaving paradigms

To verify that the contextual effects reported above were not artifacts of slow recording drift or condition ordering, we performed two complementary control analyses. First, we assessed stability by repeating the same (blocked) contextual manipulation in a subset of sessions. Our semi-chronic recording setup typically maintained stable unit isolation over several hours, especially during head-fixed passive listening. Nevertheless, because free-moving periods could potentially degrade spike isolation, we collected repeated blocks under identical Close and Far configurations. Theta-band pre-vocal LFP power remained robustly modulated across the repeated Close blocks, including call-type selectivity (Figure S6A; Kruskal–Wallis test across call types, p<0.05 for repeated Close context), but this modulation was not observed for Far condition.

Second, to test whether dPFC contextual encoding generalizes beyond discrete blocked distance categories, we implemented a dynamic interleaving paradigm in which the partner (and at times the subject) freely traversed a linear track producing continuous variation in inter-individual distance (1.0-3.1 m total separation range; track length 2.1 m). This paradigm allows Close- and Far-like distances to intermingle call-by-call rather than appearing in segregated blocks. Theta-band pre-vocal LFP power scaled with instantaneous subject–partner distance (Figure S6B), with greater power at closer distances, consistent with the block-design Close vs. Far contrast. Distance effects remained significant when controlling for vocal acoustic parameters (call duration and *f*0) in a GLM fit (distance term: p<0.05; *f*0 and duration: not significant). Similar distance-related modulation was observed irrespective of which animal (partner or subject) was positioned in the linear track, suggesting that dPFC activity reflects relational social distance. Together, these controls provide additional support, while also underscoring the need for future designs with more extensive within-session repetition or interleaving of contexts.

## Discussion

This study aimed to characterize neural activity associated with context-dependent vocal control, a hallmark of human social communication. We combined whole-cortex ECoG screening with targeted single-unit recordings in the common marmoset to identify and characterize dorsal prefrontal cortex (dPFC) contributions to pre-vocal processing. ECoG mapping revealed that dPFC exhibited the earliest and greatest increase in pre-vocal high-gamma activity among cortical areas, implicating dPFC as an early cortical site engaged before vocal onset. Subsequent single-unit recordings showed that a subset of dPFC neurons displayed pre-vocal activity that was primarily selective for call type, while also being modulated by experimentally manipulated social-distance and ambient-noise contexts. These single-neuron effects were embedded within population trajectories that separated contextual conditions, with greater low-dimensional divergence for social-distance (Close vs Far) than for ambient-noise (Close vs Noise) manipulations. Importantly, in datasets with sufficient sampling of both call type and context, social-distance context systematically shifted latent population geometry along a neural axis separating call types, potentially contributing to context-dependent biases in call selection. Together, these findings support dPFC as a candidate cortical locus where pre-vocal call-related activity and contextual modulation converge during flexible vocal preparation.

### Cortex-wide ECoG screening to localize pre-vocal frontal substrates

We initiated our neurophysiological studies with an ECoG based entire-cortical survey of vocal-production related areas, motivated by limitations in previous studies. Speech and vocal production research in humans and monkeys have found several frontal cortical areas exhibiting vocalization-related activity [33, 34, 36, 37, 39]. However, because those studies sampled only limited frontal areas per experiment, and human ECoG investigations are constrained by clinically determined coverage, the relative contributions of distinct frontal fields have remained poorly understood. Our cortex-wide ECoG screening helps address this limitation and showed that the dorsal and anterior part of the frontal cortex exhibited the earliest and greatest pre-vocal activity among sampled cortical areas (Figure 1).

At first glance, a dorsal/anterior emphasis might seem unexpected given the prominent role ascribed to ventral frontal and premotor regions (e.g., Broca’s area and ventral precentral gyrus) in human speech preparation and articulation [25–27, 29]. However, classic stimulation studies by Penfield and Roberts demonstrated that vocalizations can also be evoked from medial frontal cortex, particularly the supplementary motor area (SMA) [52, 53]. Moreover, preparatory spiking has been observed in human BAs 8a and 55b, situated anterior to SMA, prior to speech production [31]. Consistent with these humans studies, marmoset SMA and adjacent cingulate motor regions send indirect (two-synapse) projections to brainstem motoneurons innervating the cricothyroid muscle [54], providing a plausible pathway through which dorsal/anterior frontal signals could influence laryngeal control. Thus, while ventral frontal areas are central to human speech articulation, our survey positions dorsal prefrontal regions in marmosets (putatively BAs 8/9) as candidate contributors to pre-vocal control [55].

Despite the strength of cortex-wide ECoG for broad localization, several limitations motivated subsequent single-unit recordings. First, the strongest pre-vocal increases were detected at the anterior and medial edges of our electrode array, leaving open the possibility that still more anterior (e.g., BA10) or medial (e.g., anterior cingulate) sources contributed but were under-sampled. Second, ECoG high-gamma activity reflects pooled population processes; its population-averaged nature prevents inference about the individual neuron’s responses or specific computations involved [56–59]. For these reasons, we next performed targeted single-unit recordings in dPFC (BAs 8/9) while animals engaged in a behavioral paradigm eliciting context-dependent vocal control, to characterize the neuronal activity underlying the pre-vocal ECoG signals.

### dPFC primarily encodes upcoming call types

A principal finding of this study is the strong call-type selectivity of pre-vocal LFPs and single-unit activity in dPFC. Although prior work (including ours) reported differential activity across call types [36, 37], the selectivity observed here appears more pronounced. A direct quantitative comparison is not straightforward because of (a) different recording environments (sound-attenuating booth here vs. colony setting previously) [43], which likely altered background noise, social context, and thus call usage statistics; (b) shifts in call-type distributions induced by our contextual manipulations; and (c) our targeted sampling of a dPFC subregion that, based on the macroscale mapping, likely concentrates pre-vocal, call-type-selective signals. These factors could each increase apparent selectivity through improved sampling toward relevant ensembles.

Contrary to robust call-type encoding, dPFC LFPs and spiking activity showed limited relationships with tested acoustic parameters except vocal amplitude [37]. We consider three (not strictly mutually exclusive) explanations. First, in our contextual manipulations, monkeys primarily altered which call type they produced (e.g., favoring trill or trillphee in Close condition and reducing their use in the Far condition) rather than systematically modulating acoustic parameters except for vocal amplitude. If the dominant behavioral strategy is categorical selection of call type rather than graded acoustic adjustment, dPFC may be more strongly engaged in call-type selection than in specifying fine acoustic details. Second, acoustic parameters may be represented in other prefrontal areas. Our recent work indicates that ventral-anterior and dorsal-posterior prefrontal regions encode acoustic parameters [37], suggesting a possible division of labor: the recorded dPFC sector, which located anterior to our previous recording sites, specializes in call-type selection, while more posterior or ventral PFC regions contribute to control spectral or temporal parameters. Human neurophysiology similarly reports dorsal-posterior prefrontal engagement in articulator movement patterns tied to particular acoustic outcomes [31]. Although the exact correspondence between these human sites and our dPFC loci remains uncertain, a conserved organizational principle—call-type selection area positioned in the dorsal anterior area and adjacent posterior area handling fine acoustic control—could explain the present dissociation. Third, brainstem and reticular formation structures, including nucleus retroambiguus, are strongly implicated in shaping vocal acoustics and respiratory-laryngeal coordination [42, 60, 61]. Classic demonstrations of the Lombard effect (noise-induced intensity increase) in decerebrate cats show that at least some amplitude adjustments can emerge without intact forebrain control[62]. Consistent with a subcortical contribution to acoustic modulation, correlates of specific acoustic parameters have been observed in reticular formation later in the vocal production pathway but not in earlier pathway, including periaqueductal gray (PAG) [63–65]. Since stimulation of distinct PAG regions can elicit different call types, dPFC may contribute to the selection of call type, with downstream circuits participating more directly in implementing detailed respiratory-laryngeal patterning. Direct reticular stimulation, in turn, can evoke non-species-typical guttural sounds rather than full structured calls [60, 61, 66], underscoring its role in shaping components rather than triggering complete call programs. The relatively smaller difference between Noise and Close (no noise) conditions in our dPFC recordings is consistent with a model in which some acoustic adjustments, especially acoustic scaling under noise, depend on downstream circuitry. Collectively, these explanations support a distributed hierarchy in which dPFC is associated with call-type selection, and downstream cortical or brainstem nodes contribute to acoustic implementation, yielding testable predictions for future causal and simultaneous-recording studies

### Context-dependent vocal production in dPFC

Pre-vocal, call-type–selective activity in dPFC was further modulated by social-distance and ambient-noise contexts, forming distinct context-dependent neural population dynamics. A potential criticism for our methodology is that across-context differences could arise from instability in wireless, freely moving recordings rather than genuine contextual modulation. However, the population analysis after subtracting context-specific baseline activity supported the emergence of contextual modulations during the pre-vocal period (Figure S3). Moreover, our control experiments, including repeated presentations of the same context and linear-track sessions that interleaved contexts (Figure S5), produced consistent activity patterns, arguing against simple recording drift as the explanation. At the same time, because most contexts were typically sampled once per session and repeated-context sessions were limited, these controls provide partial rather than definitive evidence against all block-related confounds. Future designs with more extensive within-session repetition or interleaving will be important for more fully dissociating contextual effects from slowly varying session factors.

A second potential confound is that contextual manipulations might alter a general emotional or arousal state that in turn correlates with vocal behavior [10, 67]. The tight temporal alignment of dPFC pre-vocal activity to call onset and distinct population activity across contexts even after taking into account of context-specific baseline activity would oppose to a purely tonic emotional interpretation. Still, modest baseline shifts indicate that slower emotional or contextual states could contribute. Disambiguating these possibilities would require direct physiological or behavioral indices of emotional state, including heart rate, pupil size, and nose temperature [10, 68–71].

Although neurons encoding contexts did not consist a large proportion of recorded neurons (21%), low-dimensional population trajectories separated contexts clearly. Sparse coding of vocal initiation in related structures is not unprecedented; for example, only about 10% of neurons in PAG, a midbrain region critically involved in vocal initiation, exhibit pre-vocal modulation [63].

Thus, a limited subset of tuned dPFC neurons may be sufficient to anchor measurable population-level divergence. Because evidence for simultaneous encoding of call type and context at the population level remains limited (Figure 5), future studies should more rigorously map how these variables occupy (or interleave within) neural subspaces and how downstream decoders could extract them. Nonetheless, current data showing concurrent call-type and context signals allows us to propose a working model that representational geometry shifts across contexts are associated with context-appropriate call selection (Figure 5N).

Whereas dPFC carried information about both social-distance and ambient-noise conditions, decoding accuracy was higher for social contexts than for noise (Fig. 7), indicating preferential representation (or readout accessibility) of social context in generating pre-vocal commands. A possible interpretation is that, as discussed above, noise-dependent changes in vocal intensity (i.e., Lombard effect) are primarily controlled by subcortical areas along ascending auditory pathway [15]. A plausible division assigns volitional or strategic modulation (e.g., social-distance dependent vocal amplitude adjustments) to cortical circuits, while more rapid, reflex-like intensity scaling may rely on subcortical regions. Given the Lombard effect in decerebrated animals [62], dPFC’s specific contribution to intensity regulation under noise may be limited or indirect. Our experiments did not systematically parametrize a broad graded range of noise levels, in part because we could not further increase noise level without disturbing vocal production; thus, it remains open whether stronger or more diverse noise perturbations would enhance low-dimensional separability or recruit additional dPFC neurons.

While this study did not focus on how animals recognize contextual cues and how the brain maintains it, our finding of baseline activity modulations suggests that dPFC can retain contextual information across calls within a session rather than reconstructing it *de novo* each utterance. Social-distance recognition likely depends on visual cues, possibly relayed from visuospatial regions, including parietal and auditory cortices or hippocampal “social place” cells [72–76].

Auditory pathways may also contribute via spatial cues, partner call types, and sound intensity differences processed in auditory cortex before reaching dPFC [77–82]. Determining the pathways by which contextual signals arrive at dPFC will require simultaneous multi-site recordings and causal perturbations spanning candidate sensory and associative regions [37, 83].

### Possible neural circuits underlying context-dependent vocal control

Human speech flexibility has often been probed with highly structured tasks, for example, manipulating where critical information appears in a question to isolate answer-planning activity in the middle frontal gyrus [26, 84]. However, the neural substrates supporting rapid, context-sensitive vocal adjustments in natural conversation remain poorly understood. By combining freely interacting marmosets with controlled contextual manipulations, we extend this line of inquiry to a primate model engaged in spontaneous, socially embedded vocal exchanges. The pre-vocal modulations we observe in dPFC are consistent with a role in context appropriate vocal selection and preparation.

Although marmoset call selection is far simpler than human lexical-syntactic planning, conserved circuit motifs may bridge these scales of complexity. Comparable context-dependent vocal or song selection has been described in other non-human systems, including vocal fishes and fruit flies [85–87]. In fish, shifts in the balance of excitatory and inhibitory interactions across brainstem circuits can switch call types [85]. In drosophila, mutually inhibitory call-specific premotor ensembles are gated by the net balance of excitatory vs inhibitory sensory cues, enabling rapid selection among song elements [86]. These examples demonstrate how relatively compact circuit architectures implement flexible, context-appropriate vocal behavior.

An intriguing possibility is that primate cortex reuses analogous organizational motifs at a higher-dimensional scale: partially segregated, mutually inhibiting call-type selective populations in dPFC that are gated or gain-modulated by cortical and subcortical areas conveying contextual information (e.g., social distance, ambient noise). Such gain modulation could reshape the relative geometry of pre-vocal population dynamics across contexts. However, our present data do not establish the underlying circuit architecture, nor do they show that experimentally biasing these geometries alters call choice. Our present analyses also remain correlational: we did not implement temporally precise or projection-specific perturbations, nor real-time latent decoding to test if biasing a pre-vocal subspace alters call choice probabilities [88, 89]. Emerging closed-loop approaches, such as Online Micro Stimulation Optimization that adaptively tunes stimulation patterns to drive population activity toward target latent states [90, 91], could provide a way to test these possibilities in future work. Determining whether these circuit motifs scale, via duplication, diversification, and hierarchical embedding, could offer comparative insight into how evolution elaborated basic vocal selection mechanisms into the flexible, multi-layered control characteristic of human speech.

## Materials and Methods

The initial electrocorticography (ECoG) recordings were conducted at RIKEN (Japan) in three adult common marmosets (*Callithrix jacchus*): Nr (female, 6 years), Sa (male, 2 years), and Wa (male, 4 years). A 96-channel epidural ECoG array covered the left cortical hemisphere, enabling wide-field monitoring while animals freely produced vocalizations in a laboratory setting (surgical and implantation procedures follow Komatsu et al., 2019) [47]. All procedures were approved by the RIKEN Ethical Committee: Protocol No. W2020-2-008(4).

A second neurophysiological dataset was collected at the Chinese Institute for Brain Research (CIBR), Beijing, in two adult male marmosets (> 2 years; > 450 g at initial headcap surgery), designated H and J. Monkey H received a unilateral (left) silicon probe implantation in dorsal prefrontal cortex (dPFC); Monkey J was implanted bilaterally with two probes targeting homologous dPFC regions. Wireless recordings were obtained while animals produced vocalizations under experimentally manipulated social-distance and ambient-noise contexts. All procedures were approved by the CIBR Laboratory Animal Resource Center (Animal Protocol # CIBR-IACUC-066) and conformed to institutional and national guidelines for the care and use of laboratory animals. All surgeries were performed aseptically under general anesthesia, with postoperative analgesia and monitoring. Further methodological details (array/probe specifications, behavioral paradigm, and data processing) are described in subsequent sections.

### Vocal and neural recording for ECoG experiments

Following implantation of a 96-channel epidural ECoG array (contact diameter 0.8 mm; Cir-Tech Co. Ltd., Japan) over the left hemisphere, we simultaneously recorded cortical activity and vocalizations while marmosets freely produced calls in the laboratory. To promote robust vocal output, we used an antiphonal calling paradigm [49, 50] that exploits the species’ natural tendency to exchange contact (phee) calls when visually isolated [38, 92]. In each recording session, a “subject” monkey was placed in a small transparent acrylic cage; a “partner” monkey was positioned 2.5 m away in another cage (real partner condition). A curtain prevented visual contact while allowing acoustic interaction. In a subset of sessions, instead of a live partner we presented antiphonal responses using a loudspeaker located behind the curtain; each response was a randomly selected phee call from a library of pre-recorded partner calls (playback partner condition) [50]. Each session lasted ∼90 min. Data from real and playback partner conditions were pooled for analysis because call type and timing distributions did not differ qualitatively.

Vocalizations were recorded with handheld digital audio recorders (Zoom H5; ∼20 cm in front of the subject animal) at 48 kHz. Up to three synchronized video cameras were used to assist caller identification. Calls were segmented offline and classified into established marmoset call types using a semi-automated spectrotemporal feature pipeline followed by manual curation [38, 92]. Although phee calls predominated, trill-phee and trill calls were also identified and included in subsequent analyses.

ECoG signals were acquired wirelessly at 1 kHz (CerePlex, Blackrock Microsystems). To reduce widespread movement- and muscle-related components, we applied common median reference subtraction across all functioning electrodes prior to band-pass filtering (1–300 Hz). Neural data for vocalizations were excluded if wireless signal loss occurred any time from -3 s to +2 s relative to vocal onset. Signal loss was operationally defined as <5 uV peak-to-trough fluctuation persisting ≥25 ms. Subsequent preprocessing steps, including time–frequency decomposition, are detailed in the neural data analysis section.

### Anatomical localization of ECoG recording sites

Electrode locations were determined by co-registering pre-surgical T2-weighted structural MRI with post-operative CT scans. The fused volumetric dataset was aligned to a standard marmoset brain atlas (https://3dviewer.marmosetbrainmapping.org), and each electrode contact was assigned to cortical areas based on atlas parcellation [93].

### Behavioral paradigm to test context-dependent vocal production

To assess whether marmosets voluntarily modulate vocal behavior across social and environmental contexts, we manipulated (a) social distance and (b) ambient noise level. For social-distance manipulations, the subject and a partner were placed in separate small cages (0.5 × 0.5 × 0.5 m) inside a sound-attenuation booth (2 × 4 x 2 m). In the Close condition, cages were 1 m apart; in the Far condition, 3.5 m apart. A few partners were used across sessions for individual subjects, and data were pooled across partners. To examine dynamic coordination with changing distance (Figure S5), we replaced the partner’s small cage with a linear track (0.35 × 0.35 × 2.1 m). We recorded sessions in two configurations: partner on the track (partner controls distance) and subject on the track (subject controls distance).

For environmental noise manipulations, continuous low-frequency noise (overall 70 dB SPL) was presented in the Close (1 m) configuration, increasing background sound level in the booth from ∼30 dB to 70 dB. We generated white noise and low-pass filtered it below 5 kHz to minimize spectral overlap with the main energy of social calls (>5 kHz). In additional sessions, we also used broadband noise; because this compromised accurate acoustic amplitude measurement, we simultaneously recorded head vibration amplitude (see next section) to estimate vocal output level.

Each contextual manipulation lasts 20-30 minutes. Due to the limitations of wireless recording duration (70-90 minutes with 200mA battery), most contexts were typically introduced once per recording session and repeated-context sessions (Figure S5) were limited.

### Vocal and neural recording with silicon probe electrode

Experiments were conducted with the subject located in a small cage inside a sound-attenuation booth. We recorded neural activity during vocal production using lightweight wireless systems (Neurologger 3, Evolocus: 10 kHz neural sampling rate; SpikeLog-64, Deuteron Technologies: 30 kHz). Both systems also recorded audio inputs at 50 kHz. The logger was secured in a 3D-printed nylon housing fixed to the headcap implant. To obtain higher quality acoustic data, we simultaneously recorded with directional microphones (Sennheiser ME66) placed ∼20 cm in front of the subject and partner, routed to a Zoom H6 recorder (50 kHz).

As discussed in the above section, under elevated ambient noise conditions, far-field audio signal-to-noise ratio was reduced; therefore, we additionally used a miniature vibration sensor (Knowles BU-27135-000; 16 kHz sampling) mounted on the headcap to capture call-related cranial vibrations, similar to prior approaches in bats and songbirds [94–96]. We compared vibration signals with software-based noise-reduced audio to validate call amplitude extraction (see Vocal acoustic analysis).

Vocalizations were segmented offline from microphone and/or vibration channels and classified into established marmoset call types using a semi-automated spectrotemporal procedure (see the details in Vocal acoustic analysis) [92]. Subjects predominantly produced trill, trillphee, and phee calls; call-type distribution was context dependent. This context-dependent bias limited parts of data analysis to a few call types commonly produced across contexts: trillphee for monkey H and trill for monkey J. Also, since monkey J produced t-peep as a continuum as short trills without a clear boarder, we included t-peep as trill calls [92].

We implanted silicon probes targeting dPFC (Monkey H: left hemisphere, 64-channel A8x8-Edge-5mm-100-200-177-H64LP_30mm, NeuroNexus; Monkey J: bilateral 32-channel V1x32-Edge-10mm-50-177-VC32). The 64-channel probe comprised 8 shanks (200 µm inter-shank spacing) with 8 contacts per shank (100 µm vertical spacing). The 32-channel probe was a single linear array (50 µm contact spacing). These probes were attached to a nano-Drive (Cambridge Neurotech), allowing advancing electrodes. Neural and on-board audio streams were stored on SD cards in the loggers.

Local field potentials (LFPs) were derived by band-pass filtering 1–300 Hz and down-sampling to 1 kHz. Since our recording was localized within a few millimeters, global referencing may lose signals shared with many channels. Therefore, we simply used median of recorded signal across all channels without offline referencing. Resulting LFPs were pooled across daily sessions for subsequent analyses. For spike sorting, wideband data were median-referenced then high-pass/band-pass filtered (500–5,000 Hz) and sorted with Kilosort[97] or Offline Sorter (Plexon) to isolate single-unit activity (SUA).

### Anatomical localization of silicon probe recordings

Probe locations were estimated from pre- and post-surgical computed tomography (CT) scans. Pre-operative CT volumes were co-registered to a standard marmoset brain atlas in 3D Slicer (https://www.slicer.org/) using bregma and skull sutures as landmarks to define implantation coordinates [93, 98]. Post-operative CT confirmed the headcap position and the probe trajectory. From the post-CT, we extracted the linear path of each probe and estimated its cortical entry point within dorsal prefrontal cortex.

### Vocal acoustic analysis (common for ECoG and silicon probe recording experiments)

Vocalizations were detected using a semi-automated amplitude threshold procedure and then extracted, with custom-made matlab programs combined with other software (DeepSqueak[99], Raven Lite, Voxaboxen[100]). Each was classified into established marmoset call categories based on spectrogram inspection [92, 101, 102]. For each call, we measured duration, fundamental frequency (*f*0), and sound pressure level (SPL; call intensity). To estimate *f*0 trace, we computed a spectrogram and, for each time bin, identified the frequency of maximum power; call *f*0 was the time-average of these peak frequencies. To measure SPL, we first reduced noise from original audio [103], calculated as the root mean square (RMS) amplitude over the call duration, and corrected based on known SPL playback (measured with Brüel & Kjær model 2245).

For comparability, we applied the same noise reduction to calls recorded in no-noise conditions and report these uniformly as SPL.

Under the Noise condition, direct SPL estimation from the raw microphone channel was unreliable. We therefore evaluated two alternative intensity measures: (1) headcap vibration sensor amplitude and (2) software-based offline noise-reduced audio. After confirming a high correlation between these measures, we adopted the noise-reduction method for SPL estimation.

### Neural data analysis

All neural analyses used custom MATLAB scripts incorporating functions from the Dr. Kahana lab EEG toolbox (https://memory.psych.upenn.edu/Software). Vocal production–related ECoG and LFP activity was visualized with Morlet wavelet time–frequency transforms (6-cycle width; 4–150 Hz). For each event, we computed the wavelet spectrogram and then averaged across vocalizations.

Based on prior reports of pre-vocal suppression [37, 104–108] and inspection of LFP and SUA, we defined: baseline (−3.0 to −2.5 s relative to vocal onset), pre-vocal (−0.5 to 0 s), and vocal (call duration). Pre-vocal and vocal LFP/SUA measures were normalized by dividing with baseline activity. Time–frequency analyses revealed task-related modulation in high-gamma band (ECoG) and theta plus high-gamma ranges (LFP). To quantify these, we band-pass filtered (four-pole Butterworth: theta 4–10 Hz; high-gamma 50–150 Hz), applied the Hilbert transform, and normalized amplitudes to baseline.

For ECoG high-gamma, we detected peri-vocal peak times (window −1 to +2 s) on single trials, generated cumulative distributions, compared areas (Chi-square test), and assessed deviation from chance using 95% confidence intervals (CIs) of 1,000 temporal shuffles. Median high-gamma time courses for prefrontal channels were compared to baseline (normalized value = 1) by permutation tests (1,000 iterations).

We examined relationships between neural activity and vocal parameters (*f*0, duration, SPL) using generalized linear models (GLMs). Acoustic variables were z-scored before fitting. Coefficients and 95% CIs were reported; significance required CI excluding zero (p < 0.05). To further test the proportion of variance explained by an independent variable in a GLM after accounting for the variance explained by other independent variables, we calculated partial *R*^2^.

For LFPs, we summarized median pre-vocal activity per call and assessed call-type effects with Kruskal–Wallis test across pooled sessions, and call type and context effects with two-factor rank-based permutation test (500 times permutation). Context was coded (Close = 1, Far = 0). GLMs (as above) related LFP activity to call parameters and context.

SUA was analyzed per session. Because some call types were sparse in certain contexts, contextual SUA analyses focused on trillphees (monkey H) and trills (monkey J). A context index *Context Index = (FRclose-FRfar) / (FRclose+FRfar)* assessed modulation; FR denotes firing rate. Statistical significance of the context index was tested by comparing the firing rates for the Close and Far conditions using Wilcoxon rank sum test. Baseline vs. pre-vocal indices were compared by Wilcoxon signed-rank test. An analogous index compared Close (no noise) vs Noise. Per-neuron GLMs for pre-vocal SUA included context and vocal parameters; proportions of significant neurons were compared via Chi-square tests.

Population coding of context was examined with Gaussian Process Factor Analysis (GPFA) [41, 51]. Briefly, GPFA combines dimensionality reduction (factor analysis) with temporal modeling (Gaussian process). The advantages of GPFA are: 1) it can simultaneously take care smoothing of noisy spiking data and dimensionality reduction, unlike two stage methods, and 2) it seeks axes with greatest covariance unlike principal component analysis, which detects the greatest variance under the assumption of the same variance across observed dimensions. GPFA included neurons recorded with at least 20 trillphee calls per context (monkey H) or 30 trills (monkey J). For each iteration (500 resamples), we randomly selected matched calls (20 or 30) and computed latent trajectories; Euclidean distance between context trajectories (Close vs. Far; Close vs. Noise) was compared to distances from 500 label-shuffled datasets (Wilcoxon signed-rank test).

For selected datasets containing multiple call types across social-distance contexts (Figure 5), we performed an additional geometric analysis of the joint representation of call type and context in GPFA latent space. For each bootstrap replicate, we computed condition centroids from the latent activity during the 1 s pre-vocal window for each call-type-by-context combination. We then defined a call-axis vector as the difference between the two call types averaged across contexts, and a context-shift vector as the difference between the two contexts averaged across call types. Cosine alignment between these vectors was calculated as the dot product of the call-axis vector and context-shift vector, divided by the product of their magnitudes. Positive values indicate that context-related displacement was aligned with the call-type axis, values near zero indicate orthogonality, and negative values indicate anti-alignment.

We further analyzed contextual information encoded at the population spiking activity using decoding-based methods. We used the same data set used for GPFA analysis (i.e., pseudo population of neurons randomly sampled 500 times) and conducted pair-wise classification (Close vs. Far or Close vs. Noise) using several decoders. We used linear discriminant analysis (LDA), linear support vector machine (SVM) classifier, and long short-term memory (LSTM) neural networks, implemented in Matlab as *fitcdiscr* for LDA, *fitcsvm* for SVM, and *trainnetwork* and *classify* with a custom designed architecture for LSTM [109–111]. Briefly, LDA is a supervised machine learning algorithm to find the linear combination of firing rate patterns that best separates labeled classes. We used a linear SVM, which is also a supervised machine learning method that finds support vectors which have maximum distance from hyperplane. LSTM is a recurrent neural network that can learn temporal sequence structures of data through its ability to maintain information over long timesteps. While we used mean firing rates during the pre-vocal period for LDA and SVM, binned firing rates (100 ms bins) for pre-vocal 0.5s or 1s period are used for LSTM since it can incorporate temporal structure of data for learning. We decided to use the 100 ms bin size based on preliminary analyses testing with 1 ms and 50 ms bin sizes. These firing rates are z-scored for each neuron. Each decoding analysis underwent a 10-fold cross-validation procedure to avoid overfitting.

To get insights whether decoders used the low dimensional geometry in GPFA space, we calculated correlation coefficients between decoding accuracies and GPFA trajectory distances using Spearman’s rank correlation analysis. This analysis was separately conducted for social-distance and ambient noise contexts. We also compared coefficients between contexts using Fisher’s z-test.

In addition to decoding analysis using the full dataset, we used a knockout approach to test the contribution of each neuron to the decoding accuracy. Briefly, we replaced each neuron’s firing rates with zero to mask, trained a LSTM neural network, and tested whether and how decoding accuracy was affected. We visualized each neuron’s contribution as the change of the decoding accuracy. These decoding contributions were calculated for pair-wise classifications (social-distance contexts or ambient noise contexts), and we compared each neuron’s contributions between social-distance vs. ambient noise discriminations. Finally, to exclude the possibility that LSTM learned, instead of context-dependent neural activity change, neural modulations associated with vocal parameter changes induced by contextual manipulations, we compared each neuron’s decoding contribution with GLM coefficients (context, *f*0, duration, SPL) using spearman’s rank correlation analysis.

To assess whether context-dependent shifts in baseline activity accounted for the observed population differences, we subtracted context-specific baseline activity and repeated the population trajectory and decoding analyses. Because the subtraction of mean baseline activity can produce negative values that were incompatible with our spike-count-based GPFA implementation, we used principal component analysis (PCA) to obtain a low-dimensional representation of the baseline-subtracted activity. We then quantified distances between trajectories using the same procedure as in the GPFA analysis.

As a control experiment, monkey H was tested with repetition of the same context such as Close-Far-Close to test whether contextual effects cannot be explained by the recording instability or drift. Since SUA’s context sensitivity was diverse and population analysis required a large number of neurons, we used LFPs despite their weak contextual modulations. Call-type selectivity in LFPs was first tested for each context using Kruskal-Wallis test (p<0.05), and then examined how call-type selectivity was maintained within the same context but changed across contexts.

Furthermore, we tested how context-dependent activity changes under a more dynamically context-changing conditions. We used a linear track for one of the monkeys (partner or subject) where the monkey can freely change the distance from another monkey, instead of changing the monkey’s location discretely (Close or Far) by experimenters. For data analysis, we first extracted the partner’s (or subject’s) position using a customized video analysis tool. This tool first subtracted background image from the video, allowing us to isolate the monkey for each frame, and then calculated the center of the mass, which is used as the animal’s position within the track. The relationship between the animal’s position and neural activity was tested by partitioning positions as Close (or Far) half of the linear track and also more simply using Spearman’s rank correlation analysis for the position and neural activity. GLMs (as above) related LFP activity to animal’s position (distance), whether subject or partner is in the linear track (condition), and call parameters, except SPL.

Unless otherwise noted, all statistical tests were performed using non-parametric methods. P-values <0.05 were considered statistically significant.

## Acknowledgments

This work was supported by the Beijing Natural Science Foundation IS24043 (J.T.) and National Natural Science Foundation of China 32271083 (J.T.). We would like to thank Y. Zhu, X. Lyu, X. Fan, D. Xu for assistance in animal care, E. Han, D. Yi, Y. Ma, X. Zou, and other laboratory members for discussion, T. Okubo for technical advises of animal tracking. We are grateful for the support provided by the Tsinghua University Non-Human Primate Research Center and the Instrumentation Core and Laboratory Animal Resource Center at CIBR.

## Author contributions

Y.X., M.K., and J.T. designed research; Y.X., M.K., and J.T. performed research; Y.X., X.G., R.T. and J.T. analyzed data; All the authors wrote and edited the paper.

## Declaration of interests

The authors declare no competing interests.

## Data and code availability

The computer program codes used in this study will be made available at https://github.com/jtsunada/Xu_et_al_2025. Additional information is available from the lead contact, Joji Tsunada, upon reasonable request.

## Ethics approval

All animal procedures were approved by the Institutional Animal Care and Use Committee (IACUC) at RIKEN and Chinese Institute for Brain Research, Beijing.

---

**Figure S1.**
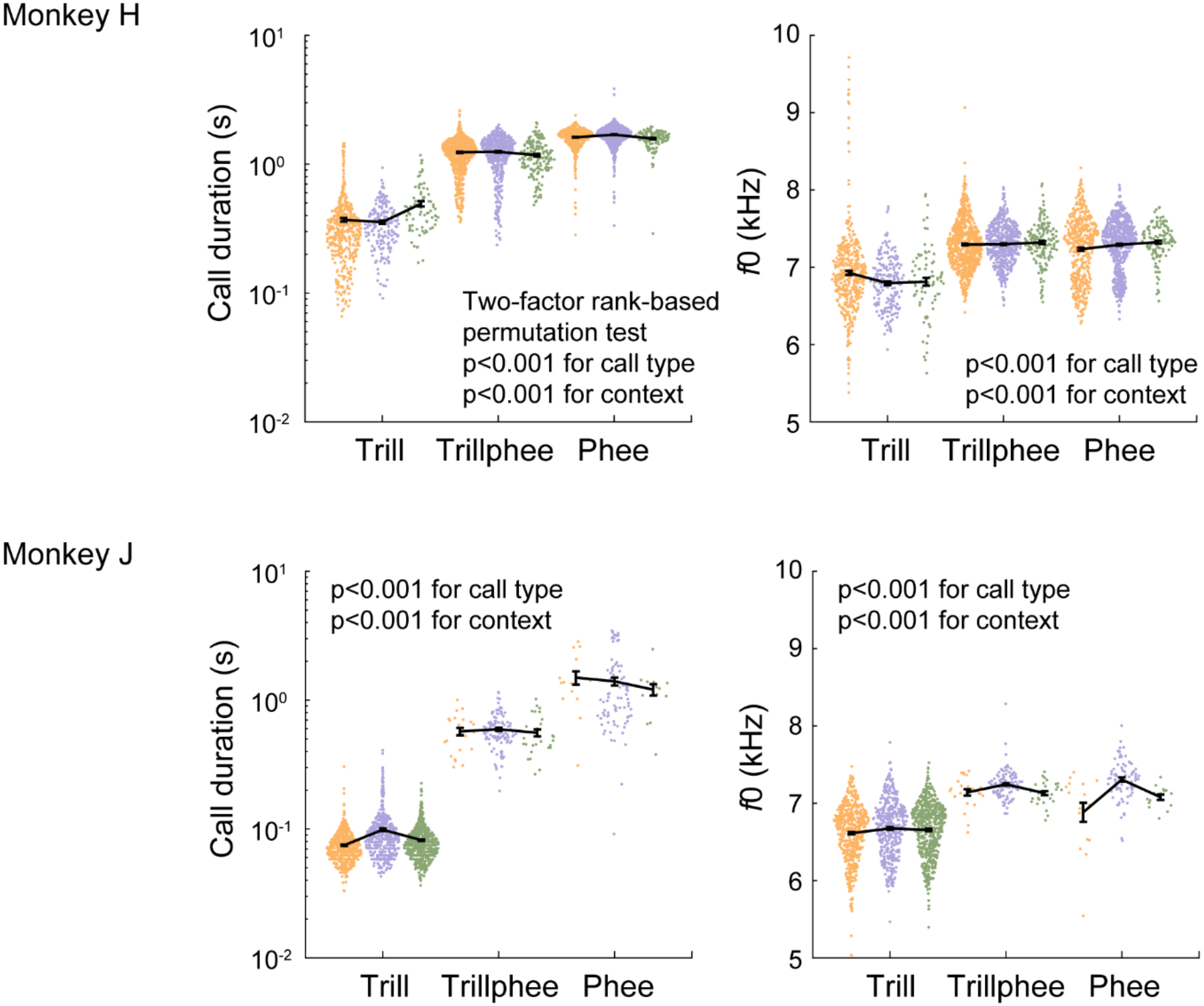
Vocal parameter modulations across contexts for each call-type. (Left) Call duration. (Right) Fundamental frequency (*f*0). Top: monkey H. Bottom: monkey J. Vocal parameters were statistically tested by two-factor rank-based permutation test (call type and context as factors, 500 times permutation).

**Figure S2.**
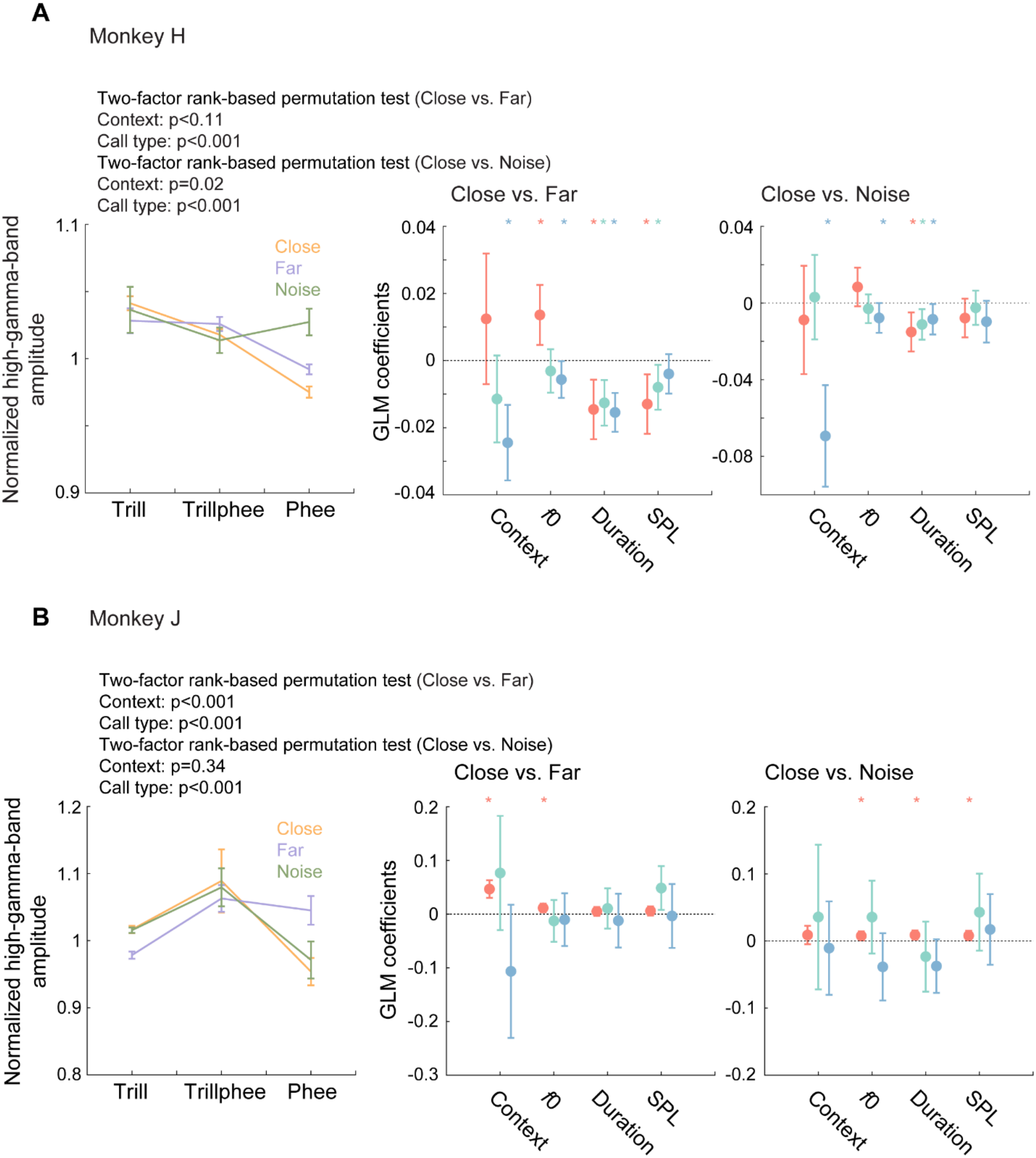
Weak context dependence of dPFC high-gamma band activity across Close, Far, and Noise contexts. For both monkey H (A) and monkey J (B), high-gamma-band activity (50-100Hz) showed significant modulations by call types, but weaker changes by contextual manipulations. (A,B) Line plots show mean and standard error of high-gamma-band amplitude of each call across three contexts. Middle and right plots (A,B) show GLM coefficients of pre-vocal high-gamma-band activity for each call type with vocal parameter variables. Coefficients of GLM fitting with their 95% confidence intervals are shown. Middle panels are for Close vs. Far comparison, and right for Close vs. Noise comparison. Asterisks indicate p<0.05.

**Figure S3.**
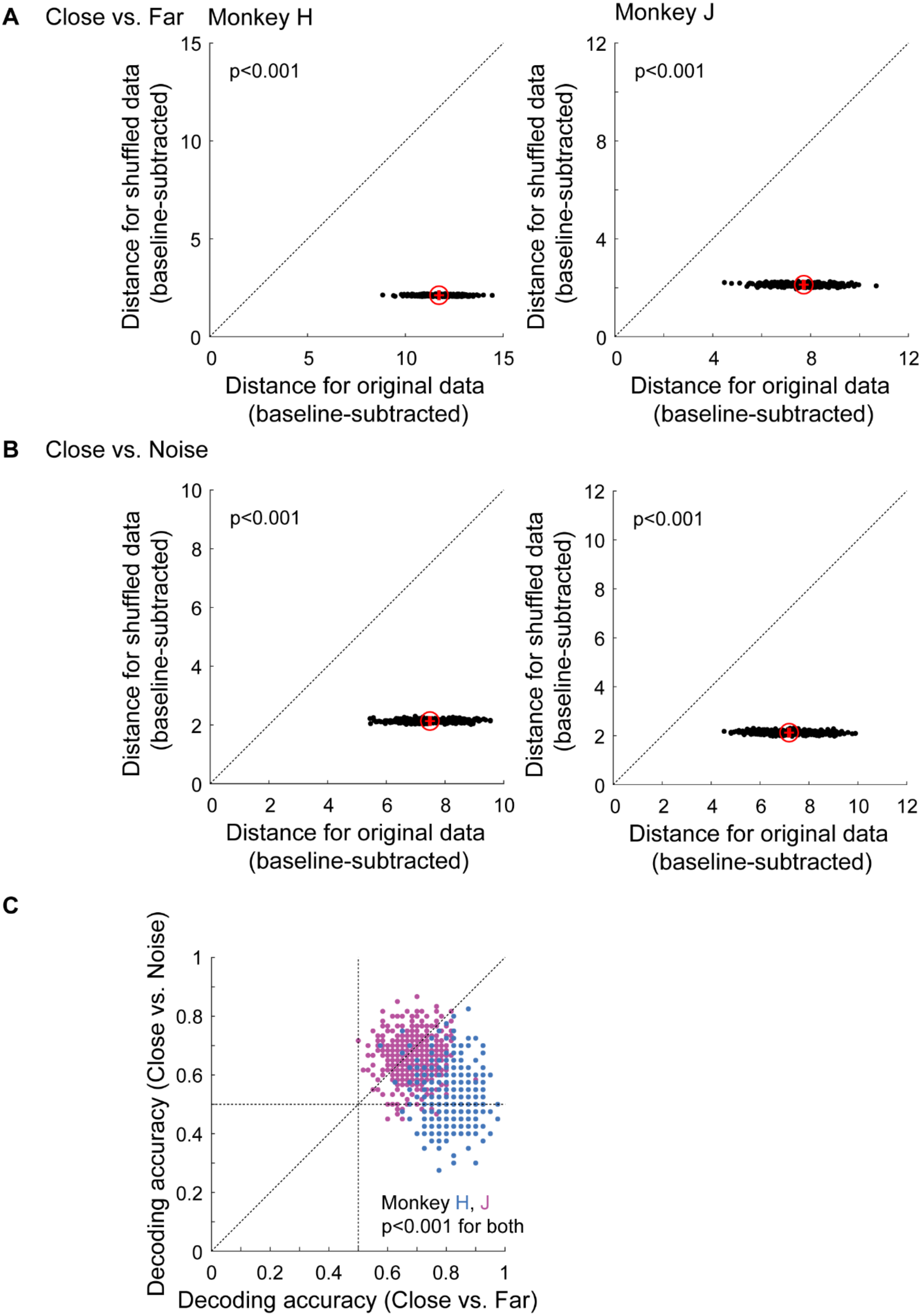
Pre-vocal separation remained significant after the subtraction of context-specific baseline activity. For both Close vs. Far context (A) and Close vs. Noise context (B), we tested the population trajectory distances after subtracting baseline activity. The trajectory distance during pre-vocal period for original pseudo population vs. corresponding shuffled data (average of 500 times randomization) showed greater separation in original data (Wilcoxon signed-rank test). Mean and standard error values are shown in red. (C) Context decoding accuracies (LSTM) using pre-vocal activity (1.0 s windows) after subtracting baseline activity. Social-distance contexts were better discriminated than noise contexts. Left panel is for monkey H and Right for monkey J.

**Figure S4.**
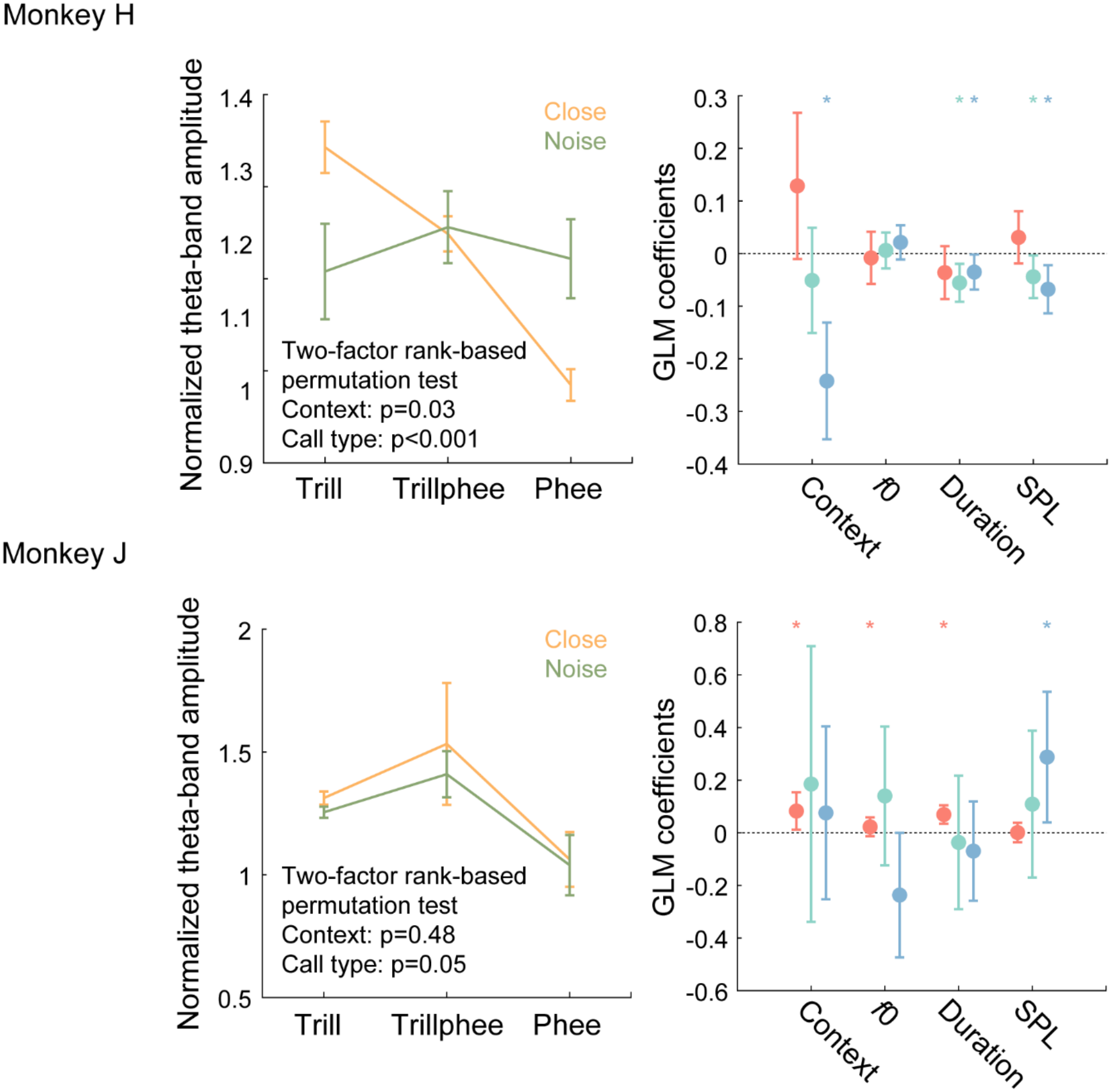
Context dependence of dPFC LFPs under Noise vs. no-noise (Close) context. For both monkey H (top) and monkey J (bottom), theta-band activity showed weaker modulations by call types in the Noise context than the Close (i.e., no noise) context. Line plots show mean and standard error. Further, ambient noise manipulations did not show significant main effect of context in theta-band activity (two-factor rank-based permutation test with context and call type as factors). GLM fits of pre-vocal theta-band activity with contexts and vocal parameters are shown (red: p<0.05).

**Figure S5.**
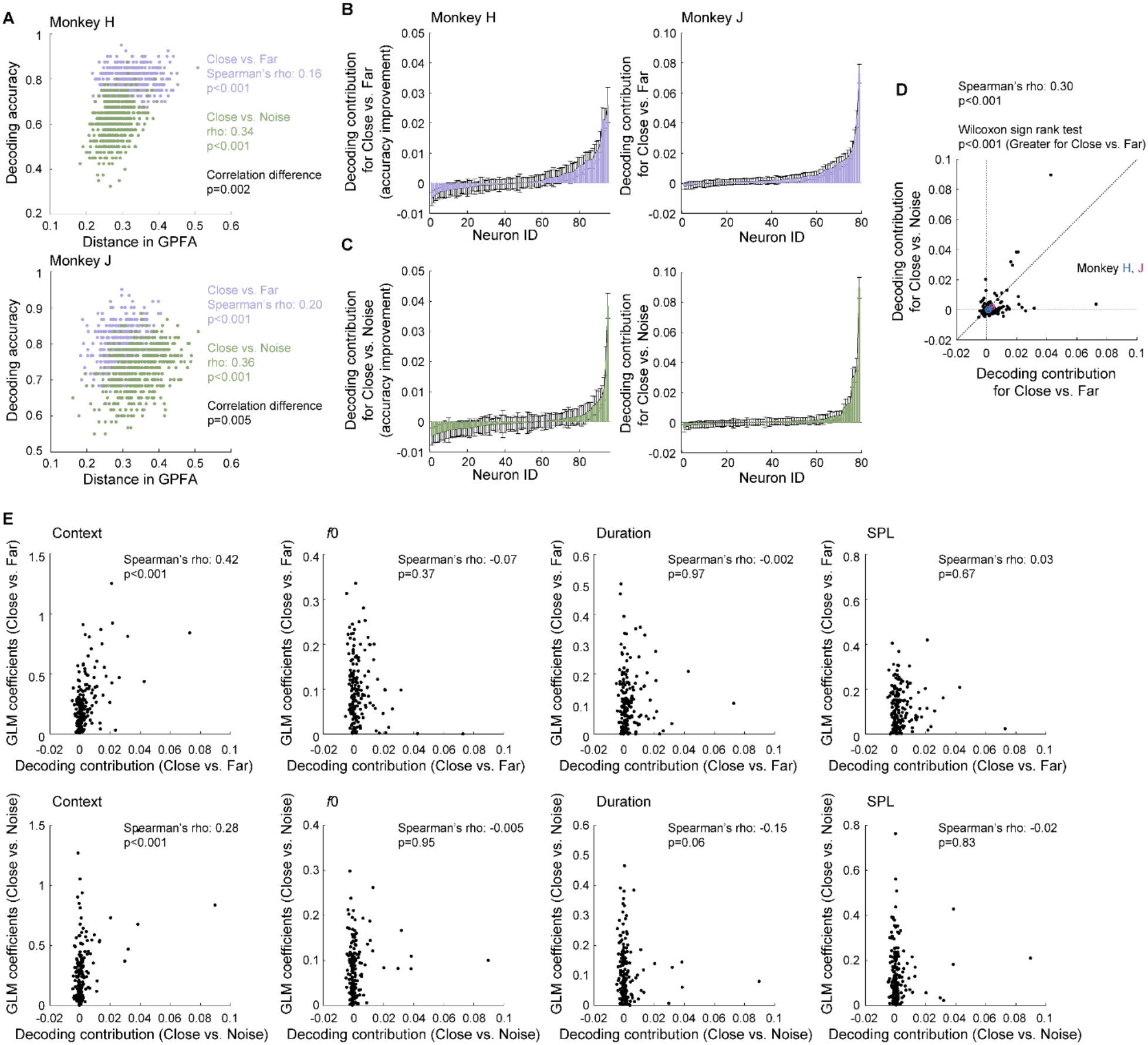
dPFC population activity discriminates social-distance (Close vs. Far) vs. ambient noise (Close vs. Noise) contexts in different ways. (A) Correlation between GPFA trajectory distance and LSTM decoding accuracy for social-distance (purple) and noise (green) comparisons. Both monkeys (left: monkey H, right: monkey J) showed greater correlations for noise comparison (Fisher’s z-test: p=0.002 for monkey H and p=0.005 for monkey J). Per-neuron contribution scores to LSTM decoding for social-distance (B) and ambient noise comparisons (C). Positive (negative) values indicate better (worse) accuracy when a specific neuron included. Error bars indicate means and standard errors. **(D)** Decoding contributions for social-distance comparison (x-axis) was greater than those for ambient-noise comparison (y-axis; Wilcoxon signed-rank test, p<0.001), with a significant correlation between them (Spearman’s rank correlation, rho=0.30, p<0.001). **(E)** LSTM decoding accuracy positively correlated with context coefficients obtained from GLM fits, but not with other vocal parameter predictors (Spearman’s rank correlation), suggesting LSTM uses contextual modulations in pre-vocal activity for classification. From left to right panels, y-axes represent context, *f*0, duration, SPL coefficients. Top (Bottom) panels are for monkey H (J).

**Figure S6.**
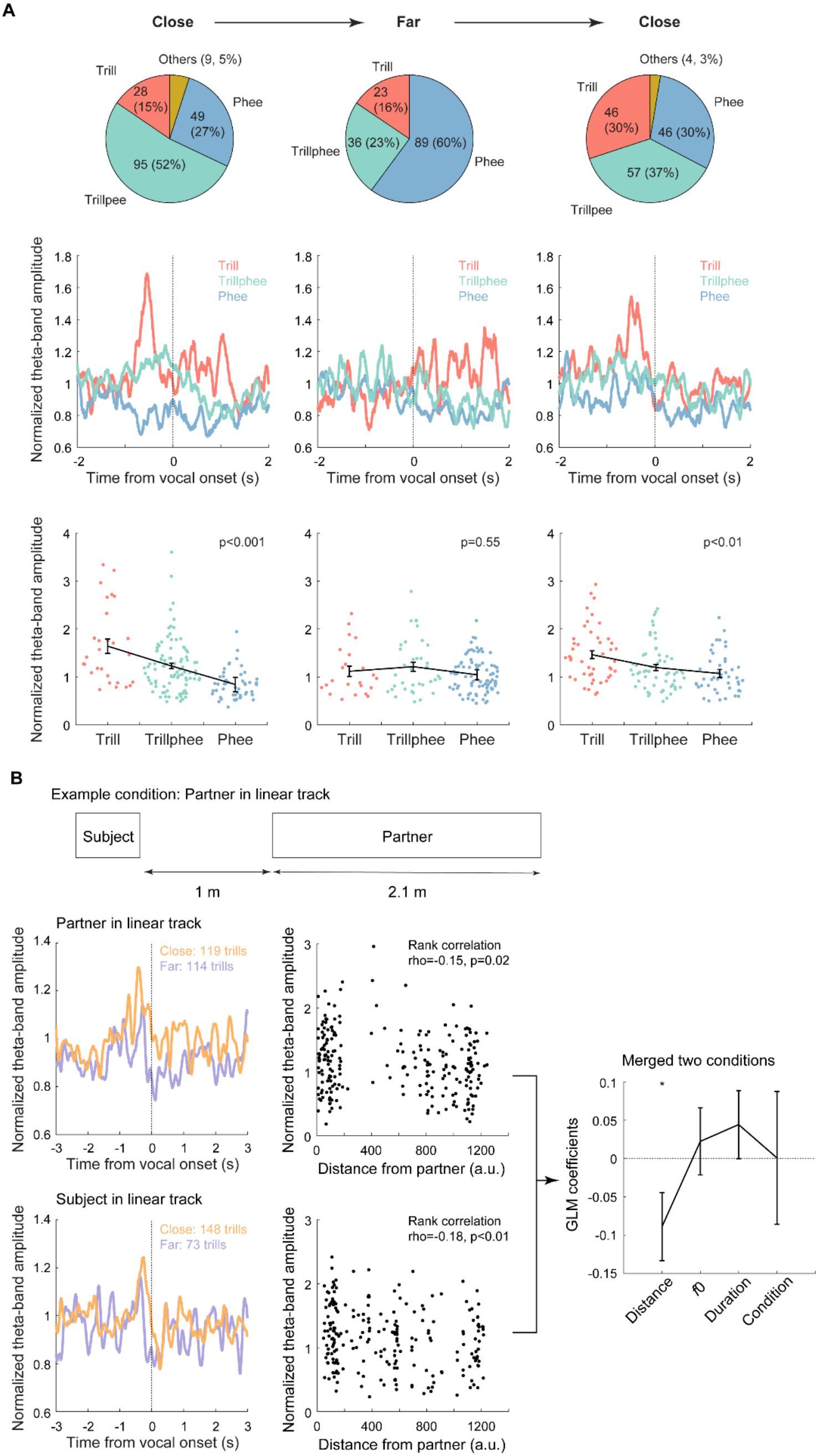
Control experiments confirm context-dependent pre-vocal dPFC theta activity in repeated and intermingled social-distance conditions. (A) Sequential Close–Far–Close blocked paradigm. Top: proportions of produced call types (trill: red; trillphee: green; phee: blue) across the three consecutive context blocks. Middle: time courses of baseline-normalized theta-band activity aligned to vocal onset for each call type in first Close, Far, and repeated Close blocks. Bottom: distributions of pre-vocal theta-band activity per call, together with mean and standard error. Call-type dependence observed in both Close blocks but attenuated in Far. Call-type modulation was tested with Kruskal–Wallis test. (B) Linear track paradigm. Top schematic: partner (or subject) freely changes position along a linear track, producing variable interpersonal distance. Bottom panels: theta-band activity time courses and distance-sorted pre-vocal activity when partner moves (upper) and subject moves (lower). Pre-vocal theta activity is greater when partner or subject was closer half of the linear track to another monkey. Scatter plots relate exact distance at vocalization to pre-vocal theta-band activity (Spearman’s rank correlation test). Right: GLM coefficients (distance, vocal parameters, condition: partner-moving vs. subject-moving) with 95% confidence intervals. An asterisk indicates p<0.05.

## Notes

### Competing Interest Statement

The authors have declared no competing interest.

